# Quiet fibrous tissue in vivid view through the lens of Atera whole-transcriptome imaging

**DOI:** 10.64898/2026.12.28.777219

**Authors:** Hiroyuki Okada, Asuka Terashima, Akinori Kanai, Yota Kin, Tomohiko Takeda, Kazumi Abe, Sakae Tanaka, Fumiko Yano, Yutaka Suzuki

## Abstract

In sparsely cellular fibrous tissues, a blank RNA map can reflect limited detection. We mapped RNA, protein and histology at five sites in one shoulder with recurrent instability and rupture of the long head of the biceps tendon. We paired Xenium RNA imaging with PhenoCycler protein imaging on the same slide. In overlapping regions of separate tendon sections, Atera whole-transcriptome imaging detected a median of 2,026 genes per cell and Xenium detected 229. For genes targeted by both assays, the medians were 647 and 221. Expected counts helped interpret sparse RNA signals in ligament. In synovium, accounting for tissue layer weakened the association between *MARCO*-positive macrophages and vessel distance. Of three tissues imaged with Atera, only tendon showed *WNT7B* RNA clearly above background. *WNT7B, MMP14* and *FZD8* transcript fractions peaked in *COL7A1*-rich tendon fibroblasts. These maps pinpoint cells in which to test whether WNT signaling regulates local collagen remodeling.

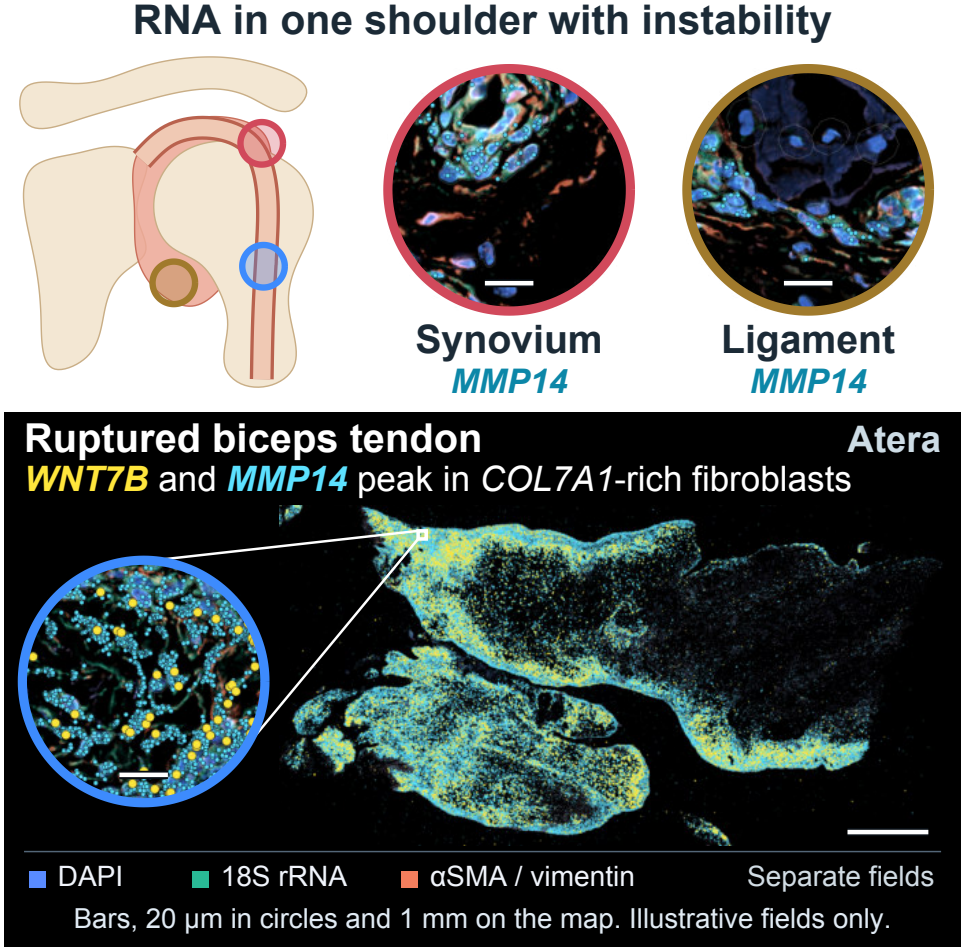

## Introduction

Single-cell sequencing has cataloged millions of human cells, ^1,2^ yet much of the molecular anatomy of tendons and ligaments remains uncharted. ^3,4^ A sparse population of fibroblasts maintains the dense collagen matrix. ^5,6^ Tissue architecture, probe specificity and segmentation shape transcript counts per cell, ^7–9^ a common benchmark for spatial assays in tumors. ^10–13^ In ductal carcinoma in situ, Wu et al. detected more genes per cell with Atera than with Xenium. ^14^ A tendon can yield many transcripts per cell and still appear *quiet* on an RNA map. The area needed to detect a gene sets the scale for mapping its expression.

Shoulder disorders are common in later life. ^15^ In a Japanese survey of 12,883 adults aged 65 or older, 14.6% reported shoulder pain lasting at least three months. ^16^ Yet little is known about how gene expression varies across the synovium, ligaments and tendons of a single shoulder. Studies of the shoulder capsule have revealed regional differences in collagen gene expression ^17^ and identified distinct fibroblast states. ^18^ Bulk assays average expression across cells, and isolating cells for sequencing breaks the link between gene expression and location.

Genetic studies nominate genes to map, but their endpoints differ. Shoulder dislocation, ^19^ surgery for degenerative rotator cuff disease ^20^ and frozen shoulder ^21^ have been studied separately. The analysis retained the original list of candidate genes from frozen shoulder studies. Two loci implicated in both UK Biobank and FinnGen contain *WNT7B*, which encodes a secreted signaling protein, and *MMP14*, which encodes a cell-surface collagenase. ^21,22^ The lead *MMP14* variant changes one amino acid of the enzyme, whereas the lead *WNT7B* variants are intronic. The targeted Xenium panel lacked a probe for *WNT7B*. Atera whole-transcriptome imaging included both genes.

Spatial maps combined RNA, protein and histology across five sites in one shoulder with recurrent instability and rupture of the long head of the biceps tendon (**Fig. 1a**). The within-person design ^23^ allowed estimates of the area needed to detect a gene and the number of transcripts expected in each region. Spatial analyses examined how tissue layers influenced cell distributions and how often cells would be neighbors by chance.

**Fig. 1.**
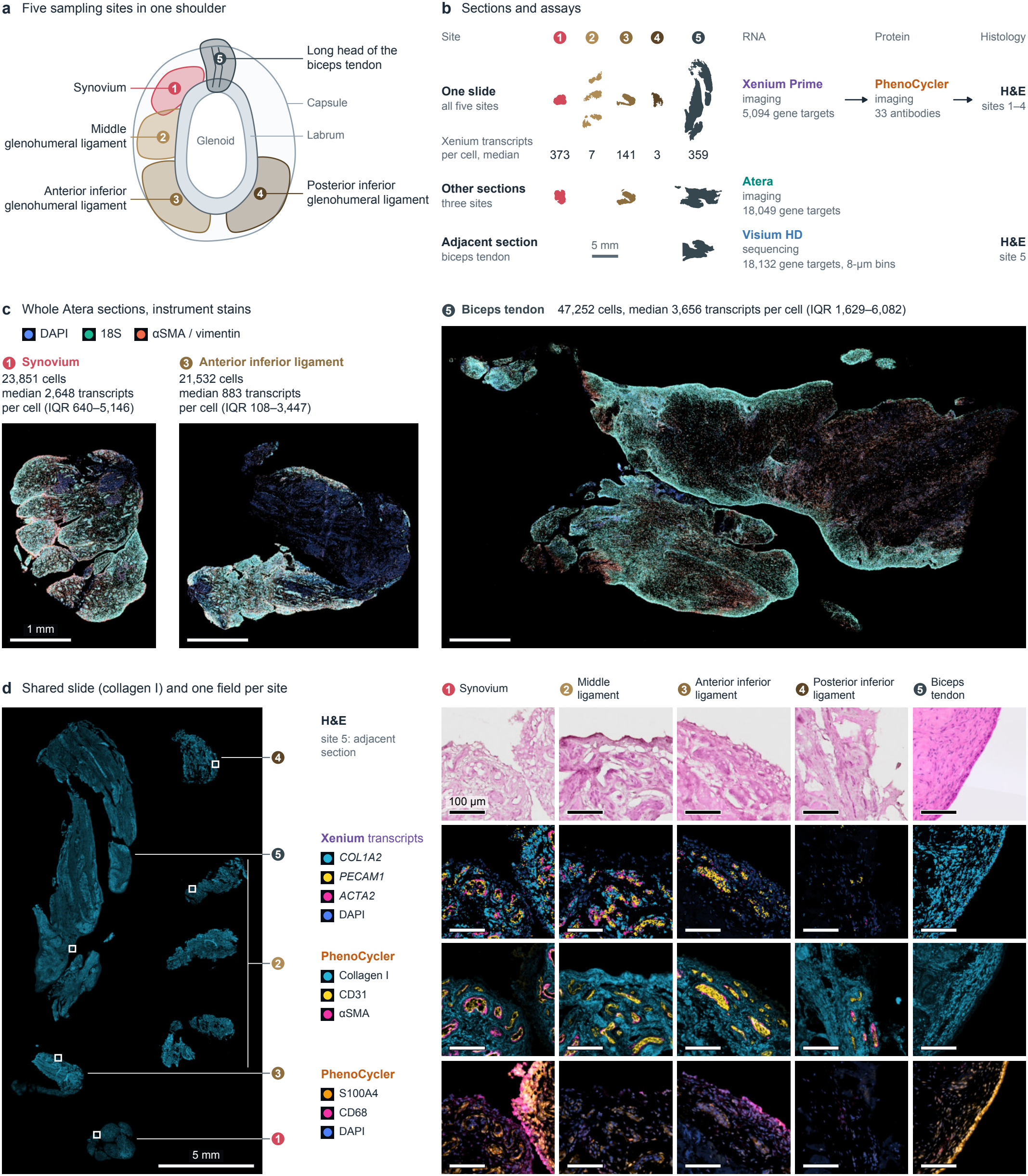
RNA, protein and histology at five sites in one shoulder. **a**, Sampling schematic for recurrent instability with biceps tendon rupture. Patches identify structures, not lesion sites or laterality. Synovium lines the whole capsule; the superior glenohumeral and coracohumeral ligaments are not drawn. **b**, Section outlines, one scale; Visium HD ends at its capture area. At site 2, one of five pieces held most of the RNA (median 239 transcripts per cell; others, 2 to 8). **c**, Stains only. Medians in **b** and **c** count cells without transcripts and do not compare the assays: sections and gene targets differ. **d**, The shared slide (bracket, pieces of site 2) and one 320-μm field per site (squares), centered on the best cell-rich 200-μm window of the piece with most cells, scored by protein alone for vessels, macrophages and collagen I (tendon, inside the Visium HD area, mainly collagen I, decorin and S100A4). The fields lie at tissue edges and are not typical: median 292, 236, 34, 6 and 388 Xenium transcripts per cell (sites 1 to 5). Dots, single transcripts in the color of their protein. The tendon H&E is from the adjacent section (same place to about 25 μm, not the same cells), because staining had damaged the tendon on the shared slide. False colors, one display range per stain and assay, gamma 0.6 (Atera, Xenium) or 0.8 (PhenoCycler). αSMA, α-smooth muscle actin; H&E, hematoxylin and eosin; IQR, interquartile range; 18S, ribosomal RNA. One patient, single sections, no control shoulder.

## Results

### Transcript counts across five sites in one shoulder

Xenium detected a median of 373 transcripts per cell in synovium and 359 in the long head of the biceps tendon. Corresponding medians in the anterior inferior, middle and posterior inferior glenohumeral ligaments were 141, 7 and 3, respectively (**Fig. 1a,b**). At all five sites, sequential imaging on a single slide paired RNA measurements for 5,094 genes (Xenium) with measurements of 33 proteins (PhenoCycler) in the same cells. Histological staining followed both imaging assays (**Fig. 1b,d** and **Extended Data Fig. 1**). Atera imaged 18,049 genes in separate sections of synovium, anterior inferior ligament and biceps tendon. Visium HD assayed 18,132 genes in a tendon section adjacent to the Xenium section (**Fig. 1b,c**). RNA and protein markers showed little agreement in identifying vascular cells in tendon (**Extended Data Fig. 2**). Protein markers therefore defined vascular cells wherever protein measurements were available.

### Check 1. Tissue area required for transcript detection

Tendon cells were sparse and their boundaries difficult to delineate. Transcript counts per unit area provided a common measure over the 14.2 mm^2^ of tendon shared by all three sections (**Fig. 2a** and **Extended Data Fig. 3**). For the median gene among the 4,876 targeted by all three assays, Atera counted 2.6 times as many transcripts as Xenium (95% interval 2.2–3.2) and 9.7 times as many as Visium HD (7.8–11.9; **Fig. 2e**). Among genes with equal numbers of probe sets, these ratios were 1.6 and 7.1. Spatial maps of individual genes showed modest agreement across sections (median *ρ* 0.24–0.37 in squares of 500 μm). Changes in expression from the lowest to the highest fifth of the tendon fibroblast gradient (**Fig. 5**) agreed closely between Atera and Xenium (2,321 genes; *ρ* = 0.88, 0.86–0.90; **Extended Data Fig. 3g**).

**Fig. 2.**
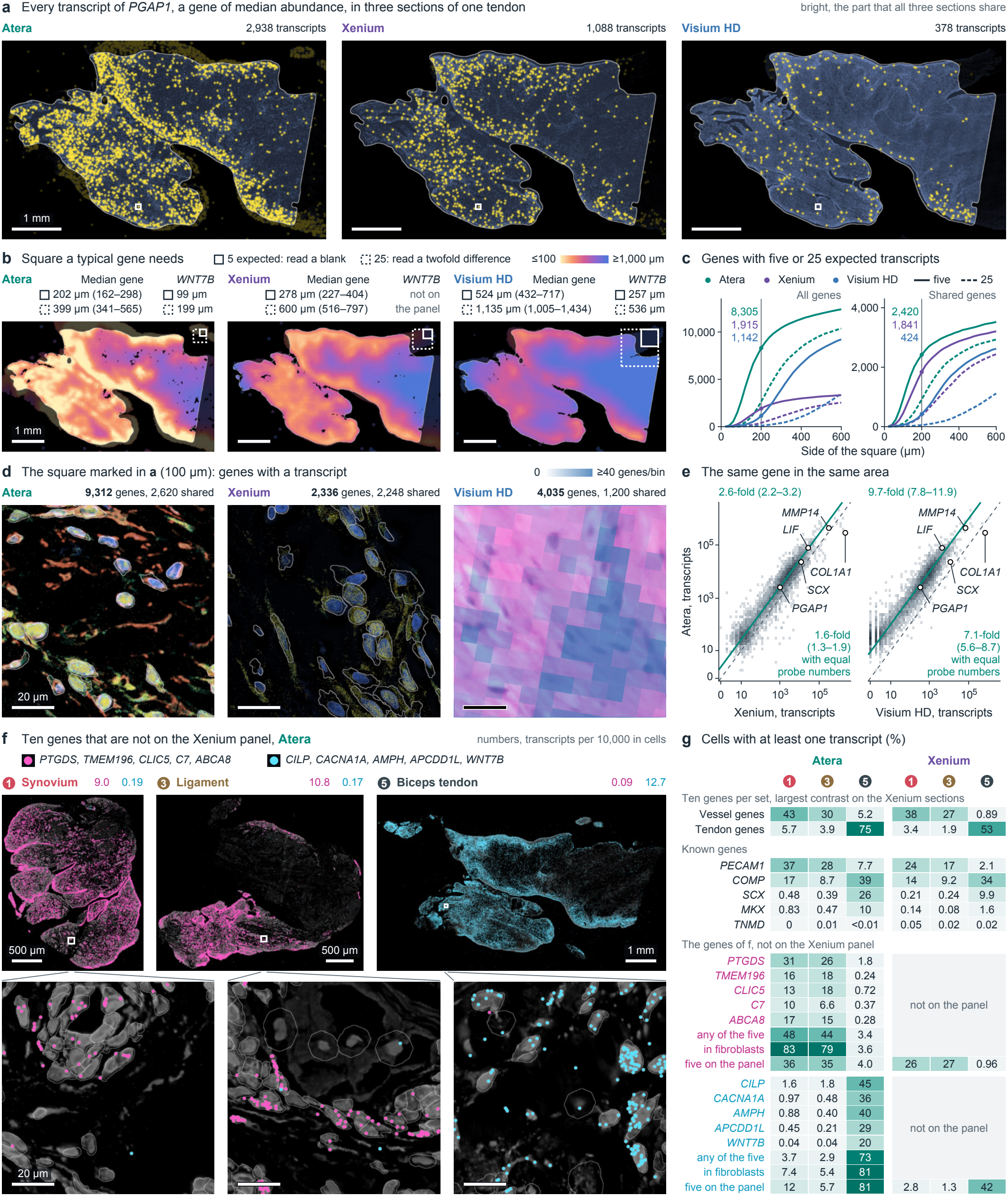
In one tendon, Atera reads more genes in less tissue than Xenium or Visium HD, and tissues also differ in genes beyond the Xenium panel. **a**, Tendon sections aligned by their outlines. Each assay used a different section, so the counts reflect both the assay and the section. Tissue, stains or inverted histology. Dots, transcripts (quality ≥20), inside or outside cells; numbers, in the shared part (14.2 mm^2^). **b**, Side of the square in which the assay’s median shared gene has five (map; solid) or 25 (dashed) expected transcripts; squares to scale; medians of 30,457 places ≥100 μm inside the outline (95% intervals, also in **e**: 1-mm blocks). Smaller squares are often blank by chance alone; 25 give 80% power for a twofold difference. **c**, At the place with median RNA. **d**, The same region, not the same cells. Blue, DAPI; green, 18S; red, αSMA/vimentin; dots and 8-μm bins, 4,876 shared genes. **e**, Shared genes in 1,306 squares; darker, more genes; solid, median ratio; dashed, equal counts. **f**, All transcripts of two sets of five genes not on the Xenium panel, chosen only by the largest contrast between tissues in every second 1-mm block, not by pathway or genetics (for synovium and ligament, without vessel genes); Visium HD measures nine. Octagons, outlines grown from nuclei. Ligament, anterior inferior; dark part, Fig. 3. **g**, Genes of **f**, and five on the panel chosen by the same rule, in the other blocks (10,305–20,458 cells; 2,927–17,568 labeled fibroblasts). Not on the panel: Xenium has no probe for these genes. Other rows and Xenium, all 17,667–72,326 cells. Ten-gene sets, vessel genes kept. Stains, γ 0.6. One patient, single sections.

For the median gene, squares expected to contain five transcripts had side lengths of 202 μm with Atera (162–298), 278 μm with Xenium (227–404) and 524 μm with Visium HD (432–717; **Fig. 2b,c**). Smaller squares can be blank by chance alone. Detecting a twofold difference between regions required roughly twice the side length. *WNT7B* RNA was detectable in 21% of tendon cells and in all 377 squares of 200 μm with at least five expected transcripts.

In the shared tissue, the median tendon cell yielded transcripts of 2,026 genes with Atera (1,722–2,239) and of 229 with Xenium (198–254). Counting only the 4,951 genes that both panels include, the medians were 647 and 221. Five Xenium panel genes selected solely for their contrast between tissues in one half of each section also distinguished the tissues in the other half. In this second half, at least one of the five genes was detectable in 81% of tendon cells, 12% of synovium cells and 6% of ligament cells. For five genes outside the panel, these shares were 73%, 4% and 3% (**Fig. 2f,g**). Of 111 genes whose share of the transcripts was at least five times as high in tendon as in synovium and ligament, 50 were outside the panel, including *WNT7B*, which ranked fifth to seventh among 7,439 genes on expression alone.

### Check 2. Gene detection in regions with little RNA

With Atera, the median cell contained fewer than 100 transcripts in 89 of 177 ligament tiles (squares of 200 μm). This threshold distinguished low-RNA tiles from RNA-rich tiles (**Fig. 3a,b**). The low-RNA tiles contained 3,766 cells with fewer than 100 transcripts (low-RNA cells). The median low-RNA cell yielded transcripts of 28 genes, only 8 of them on the Xenium panel. When tiles were ranked separately in each section by the median number of genes per cell, the middle tile had 88 genes in its median cell with Atera (31–866) and 3 with Xenium in another section (2–128; **Fig. 3j**).

**Fig. 3.**
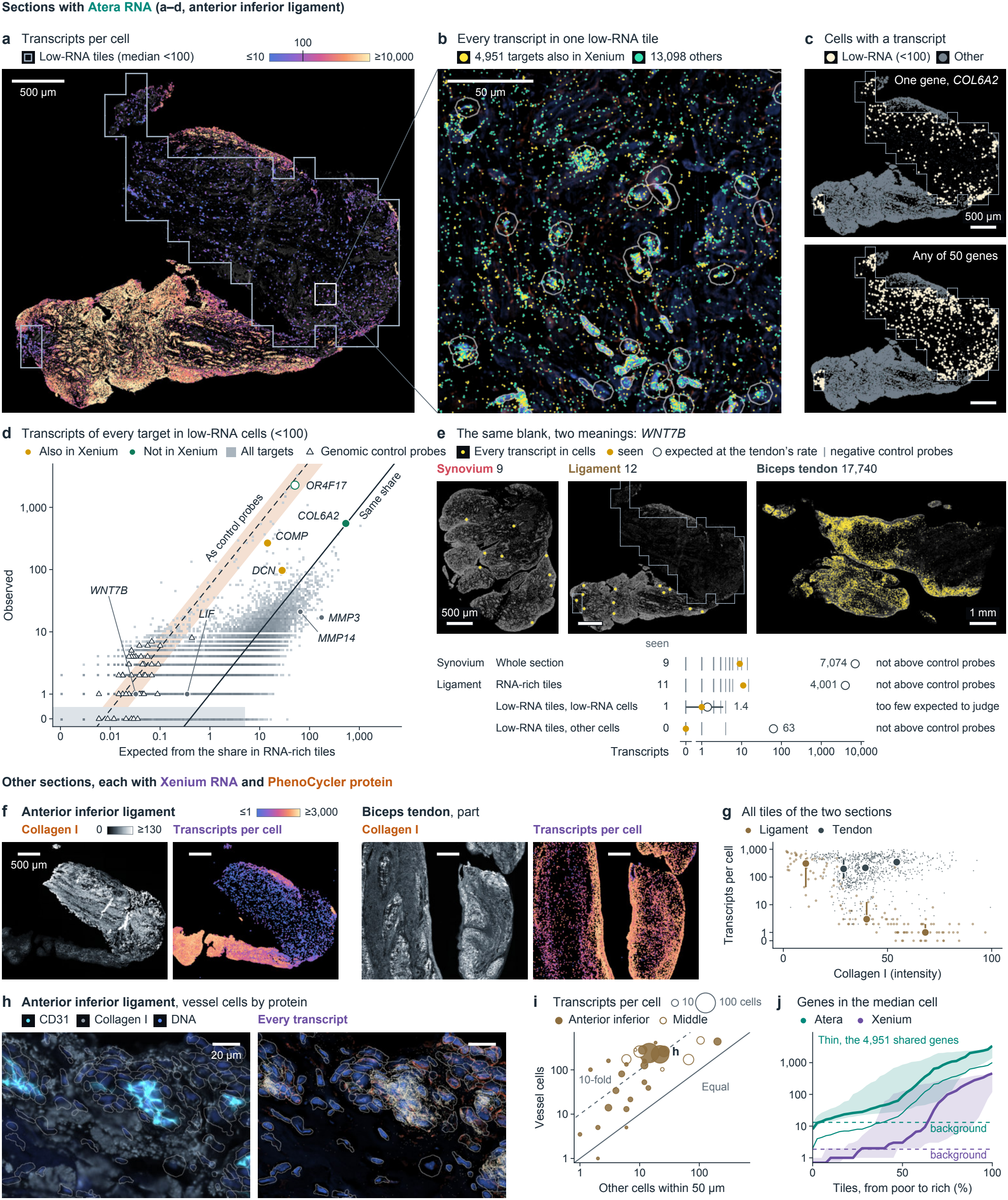
Expected transcript counts help interpret sparse Atera signals in ligament. **a**, Low-RNA tiles, Atera: 200 μm, ≥10 cells, median below 100 transcripts per cell (89 of 177). **b**, The low-RNA tile nearest the medians (genes per cell, cells). **c**, Low-RNA cells: <100 transcripts, in such tiles (3,766). Of these, 424 held *COL6A2* and 984 at least one of 50 fibroblast marker genes (Extended Data Fig. 4h). **d**, Expected, the gene’s share of all transcripts in RNA-rich tiles times the number of transcripts in low-RNA cells. Genomic control probes hold a 56-fold larger share in low-RNA cells than in RNA-rich tiles (band, 27–88). Open circle, >95% from one codeword (barcode); small gray, genes not read in low-RNA cells. Shaded, fewer than five expected: a zero says nothing. **e**, Expected if each cell held the mean *WNT7B* count of tendon cells with as many transcripts. Ticks, 81 negative control probes; not above, the probe with most counts has as many or more; too few, <5 expected. **f**,**g**, Collagen I, protein. **g**, Tiles of ≥20 cells (130, 864); medians in collagen thirds. **h**,**i**, Low-RNA tiles, Xenium: median below 20 transcripts per non-vessel cell; 20 of 97 (anterior inferior) and 9 of 259 (middle ligament) hold vessel cells (CD31 protein). Groups (steps ≤50 μm; 293 and 90 cells) against other cells within 50 μm; **h**, the group closest to the median ratio. Intervals, 95% (1-mm blocks; **d**, also probes; **i**, whole groups). **j**, Tiles of each assay’s own section, in order of the number of genes in their median cell (Atera, 177; Xenium, 143). Dashed, background: transcripts per cell expected from genomic control probes. Bands, 95% intervals. Stains: blue, DNA; green, 18S; red, αSMA/vimentin; γ 0.6. One patient, single sections.

A test for expression above background compared individual codewords (the barcodes that identify transcripts) with control probes and assessed transcript density inside and outside cells. In low-RNA cells, 340 genes passed this test, compared with 113 after random reassignment of codewords (**Extended Data Fig. 4**). *COL6A2* made up about the same share of all transcripts as in RNA-rich tiles (552 transcripts, 534 expected), whereas the share of *COMP* was 19 times as high (267 transcripts, 14 expected; **Fig. 3c,d**). On average, a single fibroblast marker gene had at least five expected transcripts in only 2% of the low-RNA tiles, but a set of 50 such genes reached this number in 98%. This set, selected using published data from other individuals, accounted for 1,700 transcripts in low-RNA cells, compared with 113 expected from background. A set of macrophage genes also exceeded background (538 transcripts), but a set of lymphocyte genes did not (115).

A gene qualified as *silent* in a region if at least five transcripts were expected and the observed count did not exceed background. For *WNT7B*, expected counts came from tendon cells matched for total RNA (**Fig. 3e** and **Extended Data Fig. 7**). Synovium yielded 9 transcripts against 7,074 expected, and RNA-rich ligament yielded 11 against 4,001 expected. Neither observed count exceeded the highest negative control probe count. Relative to the tendon rate, the upper bounds were 0.3% in synovium and 0.6% in RNA-rich ligament. In low-RNA cells, the expected count was too low for classification (1 transcript observed, 1.4 expected).

In the anterior inferior ligament, RNA was scarce where collagen I protein was dense (Spearman’s *ρ* = −0.88 over tiles), unlike in tendon (*ρ* = 0.12; **Fig. 3f,g**). Vessels provided an internal control in the Xenium section. In tiles where the other cells held a median below 20 transcripts, cells with CD31 protein contained 9.9 times (4.4–11.9) as many transcripts as other cells within 50 μm. The ratio was 13.6 (4.0–24.6) in the middle ligament, most of which failed quality control (**Fig. 3h,i**). RNA was thus detectable at these collagen-poor sites. Elsewhere, the counts alone could not distinguish RNA loss from limited detection.

### Check 3. Tissue layer and macrophage proximity to vessels

In synovium, macrophages with *MARCO* RNA occupied the lining, the surface layer of cells, whereas the vessels lay beneath it (**Fig. 4a–c**). The proportion of macrophages expressing *MARCO* was 28 percentage points (21–32) higher beyond 60 μm from a vessel than within 30 μm (**Fig. 4g**). At equal distances from the surface, 22 points (15–27) remained. Distance from open space misclassified the lining as deep tissue where folds touched. Matching cells by the local proportion of lining cells (**Fig. 4f**) left a difference of 11 points (5–16). These comparisons correspond to *as counted, at equal distance* and *at equal layer*, respectively. Macrophages with at least two of *LYVE1, MRC1* and *F13A1* showed the reverse pattern, which also weakened after matching.

**Fig. 4.**
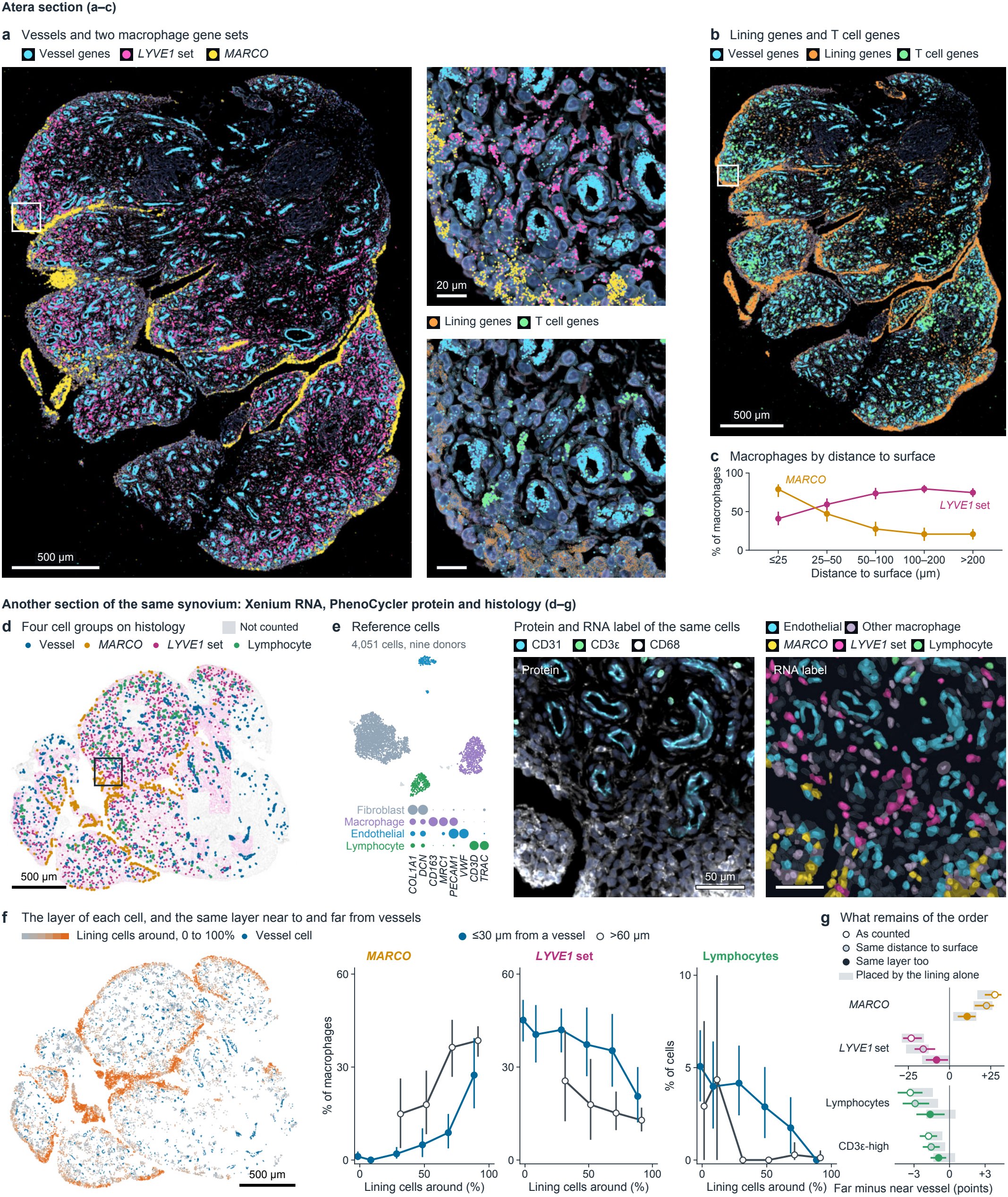
The association between *MARCO*-positive macrophages and vessel distance weakens after matching by synovial layer. **a**,**b**, Every transcript of *MARCO* and four gene sets over dimmed stains: vessel (*PECAM1, VWF, CDH5, EMCN, CLDN5*), *LYVE1* set (*LYVE1, MRC1, F13A1*), lining (*PRG4, CRTAC1, CD55, HBEGF*) and T cell (the eight genes of Extended Data Fig. 2h). Middle, the square with most of all five. **c**, 3,940 macrophages; *LYVE1* set, two or more of its genes; surface, open space of ≥20,000 μm^2^ (cut edges included). **d**–**g**, Vessel cell, CD31 or VWF protein ≥20 (of 255); other colors, readable tiles only; 65 cells of both sets drawn as *MARCO*. **e**, Left, the published cells from which the RNA labels were derived (E-MTAB-12304; Extended Data Fig. 2); dot area, share of cells with the gene. Right, the square richest in vessel, CD3ε-high (top 1% of non-vessel cells) and CD68-high (top 5%) cells. **f**, Layer: share of lining cells (two or more lining genes) within 25 μm; macrophages and vessel walls left out. Right, six classes of this share (≥25 cells, ≥10 blocks). **g**, Far (>60 μm) minus near (≤30 μm) a vessel cell, for cells of known layer: 631 and 906 macrophages; lymphocytes, among all 1,660 and 2,354 cells outside vessel walls. Distance in five bands, layer in six classes. *MARCO*: 28 points as counted, 22 at equal distance, 11 (5 to 16) at equal layer. Pale bars, random marks set by the lining alone, measured in two other ways (outer limits of two 95% ranges, 1,000 draws each): 19–22 points at equal distance, 7–11 at equal layer. Lines, 95% bootstrap intervals over 200-μm blocks. One patient, single sections; any synovium may show this order.

**Fig. 5.**
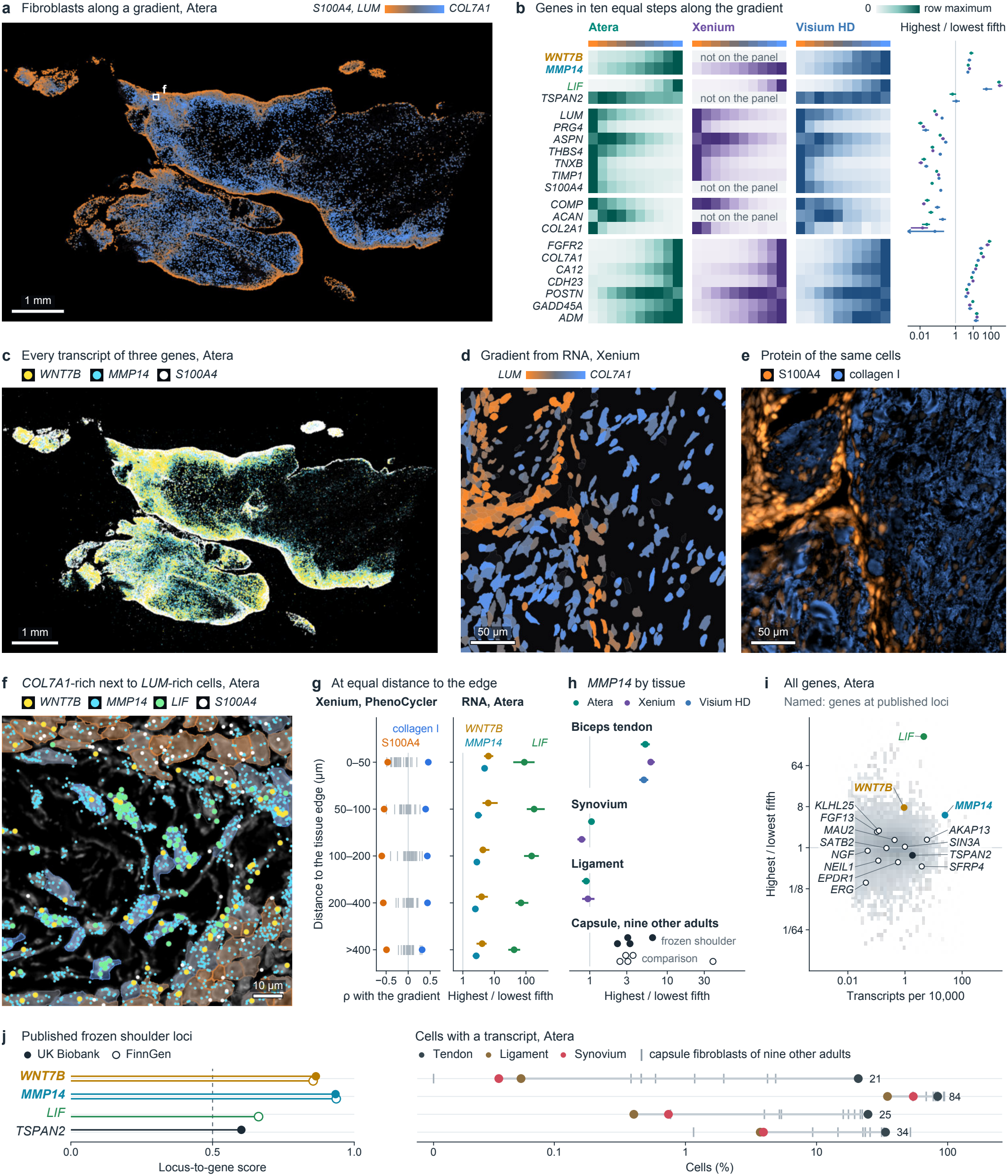
*WNT7B* and *MMP14* peak in *COL7A1*-rich fibroblasts of the biceps tendon. **a**, The gradient orders cells by RNA: rank of 35,175 fibroblasts on the first principal component of 2,000 variable genes (3.2% of variance), learned without 13 genes named in connection with frozen shoulder. 65% of the lowest and 1% of the highest fifth lie within 50 μm of the edge. **b**, Transcripts per 10,000 in tenths of fibroblasts (Xenium, 51,406) or 48-μm squares (Visium HD, 4,766); no gene enters its own score. Below the genes of **j**: genes of *LUM*-rich fibroblasts (lowest fifth), *S100A4, COMP*, two cartilage genes, genes of *COL7A1*-rich fibroblasts (highest fifth). *LUM*-rich cells (nature unknown) held *PRG4* and RNA of cartilage genes or *COMP*. Atera, *WNT7B* 7.7-fold (6.1–10.2), *MMP14* 5.2-fold (4.5–6.0). Lines, 95% intervals (1-mm blocks: 42, 72, 31; elsewhere 0.5 mm); arrow, to 0. **c**, Brighter, denser; scale differs by gene. **d, e**, Field ≥50 μm inside the edge that holds most cells of its rarer outer fifth; unfilled, not counted. **f**, Place ≥50 μm inside the edge where the rises of *WNT7B* (lowest fifth 1, highest 12 transcripts) and *MMP14* are closest to those of the section. Gray, stains; tint, gradient. **g**, Left, 33 antibodies and DNA stain, 51,295 cells; right, fifths formed anew inside each band. **h**, Atera weights of **a**; circles, persons; ligament, anterior inferior. **i**, 12,486 genes, ≥200 transcripts; gray, their number. **j**, Left, highest locus-to-gene score in each frozen shoulder GWAS (Open Targets; dashed, 0.5). *LIF* and *TSPAN2* are candidates from one cohort each. Right, index shoulder, cells with ≥1 transcript; numbers, tendon; ticks, capsule fibroblasts of nine other adults. The maps do not test association with disease. One patient, single sections.

In simulations, the same macrophages received marks based solely on the lining. These marks produced an apparent difference of 20 to 24 points as counted and 7 to 11 points at equal layer (**Fig. 4g** and **Extended Data Fig. 5**). The 11 points remaining in synovium were within the range produced by the lining alone in this Xenium analysis. In a separate simulation, the analysis recovered the full difference of 20 points introduced independently of the layer. In ligament, 22 points (14–32) remained, exceeding the 8 to 11 from the lining alone. With Atera, the synovial result depended on the definition of lining cells.

Of two predictions from a published capsule study, ^18^ one was testable in this shoulder. Macrophages expressing *MERTK, LYVE1* and *MRC1* were predicted to pair more often with *DKK3* fibroblasts than with other fibroblasts. In synovium, the prespecified analysis instead found fewer such pairs (*P* = 0.025; Methods).

### *WNT7B* and *MMP14* rise along a gene-expression gradient of tendon fibroblasts

Of the three tissues measured with Atera, only the ruptured biceps tendon had *WNT7B* RNA clearly above background (17,740 transcripts). All three transcribed *MMP14*, but its share of all transcripts was four to five times as high in the tendon (**Extended Data Table 1**; **Fig. 5j** shows the share of cells with each gene). Principal component analysis of 35,175 tendon fibroblasts used 2,000 genes, excluding 13 genes selected from external genetic studies. The leading component (3.2% of the variance) ordered cells along a broad gradient of gene expression (**Fig. 5a**). The gradient reflects transcriptional similarity. Neighboring cells tended to resemble one another, but the gradient has no defined spatial direction. Fibroblasts in the *LUM*-rich lowest fifth also expressed *PRG4* and genes associated with cartilage. Those in the *COL7A1*-rich highest fifth also expressed *FGFR2* (**Fig. 5b**). Both labels refer to positions along the continuum of expression.

From *LUM*-rich to *COL7A1*-rich fibroblasts (lowest to highest fifth), the share of all transcripts rose 7.7-fold (6.1–10.2) for *WNT7B* and 5.2-fold (4.5–6.0) for *MMP14* (**Fig. 5b,c**). The share of cells with *WNT7B* RNA rose from 11 to 50%. Few similarly abundant genes rose as steeply (**Fig. 5i**). With the same gene weights in the other two sections, *MMP14* rose 6.1-fold with Xenium and 5.0-fold with Visium HD, where *WNT7B* rose 6.0-fold. One codeword accounted for 98% of the 16,048 *WNT7B* transcripts in the Atera tendon fibroblasts. The second codeword contributed only 242 transcripts, but its transcript fraction also increased across all five quintiles, with a 12.5-fold difference between the highest and lowest (**Extended Data Fig. 6c**).

*MMP14* rose mostly from the lowest to the middle fifth (3.2-fold, then 1.6-fold), whereas *WNT7B* rose across the whole gradient (2.5- and 3.0-fold). Both rose in each of five distance bands from the tissue edge (**Fig. 5g**). Within each tile and distance band (*the same place*), cells were ranked along the gradient and split at the median. From the lower to the upper half, *MMP14* rose 1.4-fold (1.4–1.5) and *WNT7B* 2.0-fold (1.7–2.2). Edge proximity and expression of cartilage genes or *COMP* overlapped extensively with the *LUM*-rich end of the gradient. In total, 98% of the lowest fifth lay within 100 μm of the edge or contained such RNA. Among cells without such RNA at the same place, *MMP14* hardly rose (1.1-fold), but *WNT7B* still rose (1.6-fold; **Extended Data Fig. 6**).

Protein abundance measured in the same cells as Xenium RNA also varied along the gradient. Among 33 antibodies and a DNA stain, S100A4 had the strongest negative correlation with it (*ρ* = −0.69) and collagen I the strongest positive one (*ρ* = 0.45; **Fig. 5d,e,g**). Among other candidates from frozen shoulder studies, *LIF*, a candidate found in only one cohort, rose most. Of 12 other measurable candidates, four rose 1.5- to 2.4-fold, four showed no clear change and four fell.

In a separate public dataset of rotator interval capsule fibroblasts from nine adults, ^18^ *MMP14* also rose, 3.8-fold in the four with frozen shoulder and 3.6-fold in the five others. Neither rise was reached along any of 1,000 shuffled gradients (**Fig. 5h** and **Extended Data Fig. 6i**). *WNT7B* transcripts were too sparse in these cells to estimate a change. In the shoulder studied here, *MMP14* did not rise in synovium and ligament (0.79- to 1.05-fold), where the gradient was less clearly defined.

### Check 4. Cell proximity in ligand–receptor maps

Two genes on the original list, *WNT7B* and *LIF*, encode ligands in the WNT and gp130 cytokine pathways, respectively. A link required receptor RNA in one cell (for frizzled receptors, also *LRP5* or *LRP6* RNA) and ligand RNA in another cell within 30 μm (**Fig. 6a**). In tendon, the most frequent link was *WNT7B*–*FZD8* between fibroblasts, at 221 of every 1,000 fibroblasts (192–246; **Fig. 6b,e**), closely followed by *WNT5B*–*FZD1* (206) and *WNT7B*–*FZD1* (194). In synovium and ligament, the most frequent WNT link involved endothelial cells with *FZD4* RNA (238 and 140 of every 1,000 endothelial cells; **Fig. 6c,d,i**).

**Fig. 6.**
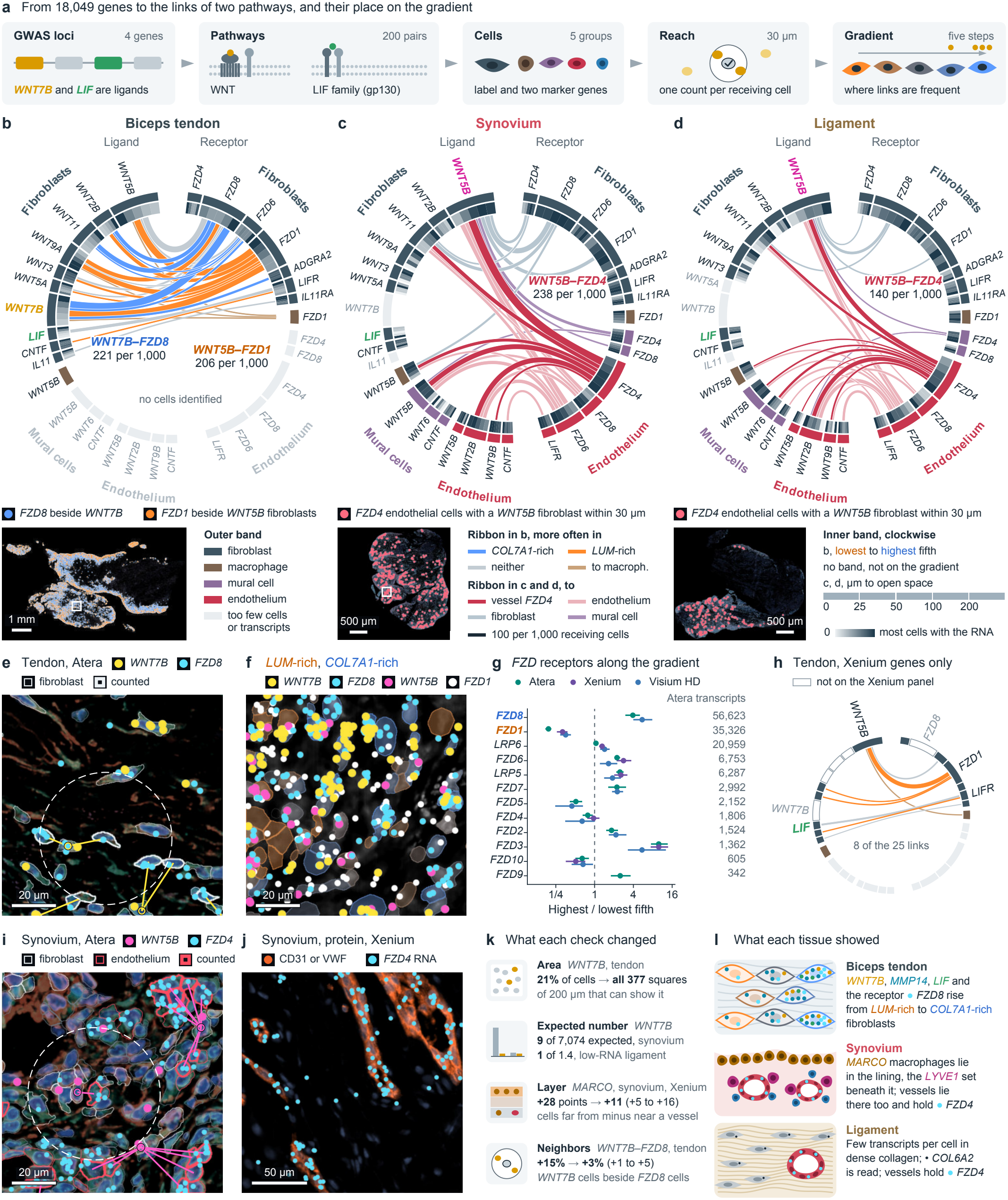
*WNT7B* and *FZD8*, which encodes one of its receptors, are both most frequent in *COL7A1*-rich fibroblasts of the tendon. **a**, Pathways selected using external GWAS loci (Fig. 5j). **b–d**, Largest 25 of 332, 1,037 and 729 links (Atera). A receiving cell counts when it holds the receptor (*FZD* with *LRP5/6*; *LIFR* and *IL11RA* with *IL6ST*; *ADGRA2* with *RECK*) and another cell within 30 μm the ligand. Ribbons show proximity, not binding; compare order, not width, between tissues. More often in *COL7A1*-rich or *LUM*-rich fibroblasts, ≥1.5 times as frequent in the highest or lowest fifth of the gradient (Fig. 5a), interval excluding 1. Pale, under 100 cells or 50 ligand transcripts. **e**,**i**, 100-μm windows with most counted cells, in the tile of Extended Data Fig. 8c and the interior tile with most. Lines, nearest ligand cell (ring); dashed, 30 μm around one counted cell. Stains as in Fig. 1c. **f**, Window whose ratios between the two fifths are most like the section’s. **g**, Gradient learned without these genes. No dot, not on the panel or under 100 transcripts. *FZD3* rises more (9.9-fold, Atera) on few transcripts. In nine other adults *FZD8* did not rise. **h**, Smaller ribbon scale. **j**, Tile with most vessel cells. **k**, Atera, except Layer. Low-RNA ligament, low-RNA cells of Fig. 3. Neighbors, excess of *WNT7B* cells around *FZD8* fibroblasts over other fibroblasts; then at equal tile, RNA amount and place on the gradient (1.6% when *WNT7B* is reassigned at random). **l**, Drawing, not data. 95% intervals, bootstrap over 1-mm blocks (31–72; synovium and ligament, 400 μm; Layer, 200 μm). One patient, no control; three assays, different sections.

Cells positive for CD31 or VWF protein contained *FZD4* RNA more often than others in the same tile, by 33 and 31 percentage points (**Fig. 6j**). The Xenium panel could have shown only 8 of the 25 links drawn for tendon (**Fig. 6h**).

In tendon, the proportion of neighboring fibroblasts expressing *WNT7B* was 15% higher (10–21) around *FZD8*-positive fibroblasts than around *FZD8*-negative fibroblasts. The excess was 8% (5–11) within tiles at equal RNA content and 3% (1–5) after further matching on gradient position (**Fig. 6k**). Random reassignment of ligand positivity among matched cells yielded a mean excess of 1.6%. The analysis detected a simulated excess of 20% in all 100 trials.

CD55 and its receptor ADGRE5, proteins that act by contact, ^24^ behaved similarly. In synovium, the share of *CD55* cells among fibroblast neighbors was about 1.5 times as high around macrophages with *ADGRE5* as around those without it, but only 5 to 6% higher at equal layer, with both imaging assays (**Extended Data Fig. 8**). In contrast, the excess of endothelial cells with *JAG1* around fibroblasts with its receptor gene *NOTCH3* ^25^ persisted at equal layer, at 13% with Atera (7–21). Xenium agreed in direction but had too few transcripts for certainty (15%, 0–35). The analysis plan listed *JAG1* alone for descriptive purposes. Misassignment of mural cell RNA could also explain the excess. Neither of the two planned contact pairs (*CD55* with *ADGRE5*, and *JAG1* or *DLL4* with *NOTCH3*) met the prespecified criterion with both assays.

Expression patterns differed among WNT response genes. Two previously examined genes, *NKD1* and *NOTUM*, rose steeply along the gradient, whereas neither *AXIN2* nor a prespecified gene set rose.

Both *WNT7B* and *FZD8* were most frequent in *COL7A1*-rich fibroblasts, accounting for much of the observed proximity. The matching rule was set after the two genes had been observed together in Atera tiles and before analysis of *FZD8* along the gradient or in the Visium HD section. From the lowest to the highest fifth, *FZD8* rose 3.9-fold with Atera (3.0–5.1) and 5.5-fold with Visium HD (4.0–7.9), more steeply than 96% and 99% of similarly abundant genes (**Fig. 6g**). It also rose 1.6-fold (1.5–1.7) from the lower to the upper half of the cells at the same place. In capsule fibroblasts from the nine other adults, however, *FZD8* did not rise (1.0-fold, 0.7–1.4). In the tendon, *FZD1*, the family’s next most abundant receptor, fell to one-fifth of its share, and where *LIF* rose, its receptor genes fell to about half. Thus, *WNT7B*–*FZD8* links were 2.2 times (1.8–2.6) as frequent in *COL7A1*-rich as in *LUM* -rich fibroblasts, whereas *WNT5B*–*FZD1* links were only 0.27 times (0.22–0.33) as frequent (**Fig. 6b,f** and **Extended Data Fig. 8h**).

## Discussion

In the ruptured biceps tendon, whole-transcriptome imaging revealed a pattern that the targeted panel could only partly resolve. From *LUM* -rich to *COL7A1*-rich fibroblasts, the transcript fraction rose 7.7-fold for *WNT7B* and 5.2-fold for *MMP14*. The receptor gene *FZD8* was most frequent in the same fibroblasts. This shared distribution explained most of the apparent proximity of cells expressing *WNT7B* to those expressing *FZD8* (**Fig. 6k,l**). Outside the tendon, interpretation depended on the expected transcript count. At the tendon rate, synovium would have yielded 7,074 *WNT7B* transcripts and RNA-rich ligament 4,001. The observed counts were 9 and 11, respectively. In the cells with the least RNA, even the tendon rate would have yielded too few transcripts to draw a conclusion.

In the part of the tendon that all sections share, Atera read a median of 2,026 genes per cell, nearly nine times the 229 read with Xenium. Among genes targeted by both assays, Atera detected about three times as many genes per cell. In the area-based comparison, the median Atera-to-Xenium transcript count ratio fell from 2.6 to 1.6 when we restricted the analysis to genes with equal numbers of probe sets. Section differences could also contribute. For a typical shared gene, the side length needed to expect five transcripts was 202 μm, against 278 μm with Xenium and 524 μm with Visium HD. Atera showed gene expression even in ligament with little RNA, where expected counts helped us interpret a lack of signal. In synovium, macrophages with *MARCO* lay in the synovial lining. Matching by layer weakened their apparent association with distance from vessels.

We combined four established checks in one program and measured their error rates against known answers (**Supplementary Note 1**). In squares of 200 μm, genes that the tissue transcribes were blank in 11 to 49% of cases, but in fewer than 1% where at least five transcripts were expected. Comparisons of spatial assays have counted transcripts per cell or gene, mostly in tumors, ^11–14^ whereas the area a gene needs is measurable even where cells are sparse.

The tendon gradient has several possible origins. The long head of the biceps normally glides over bone, with fibrocartilage under compression and tendon under tension elsewhere. ^26,27^ Repair after rupture could also contribute to the distribution of *WNT7B* and *MMP14*. Of four genes elevated in fibroblasts of ruptured human quadriceps tendon, ^28^ *ADAM12* and *POSTN* rose along our gradient, whereas *COL3A1* and *TNC* fell. Recurrent instability could alter loading and drive tissue remodeling. Cyclic strain raised *MMP14* RNA in cultured rotator cuff fibroblasts, ^29^ and diseased tendon contained more *MMP14, POSTN* and *FGFR2* RNA than macroscopically normal tendon from the same patients. ^30^ All three rose along our gradient. Their contributions to the pattern in this shoulder remain uncertain.

The public genetic data address a different question. In an exploratory lookup of the two lead variants against broader shoulder lesion endpoints, the *WNT7B* variant led a credible set for ICD-10 M75. FinnGen returned a set with a different lead at the same locus (**Extended Data Table 1**). M75 includes adhesive capsulitis as well as rotator cuff disorders, so this overlap cannot establish an association independent of frozen shoulder. The lookup returned no corresponding set for the *MMP14* variant. Neither lead was listed as a significant cis-eQTL for its respective gene in the six GTEx tissues examined, none from a joint. We cannot infer genetic susceptibility to instability or rupture from these data. In the independent capsule dataset, *MMP14* rose along the projected gradient in both diagnostic groups, further limiting any claim of disease specificity.

Regional sampling matters because fibroblasts from a single tendon can differ severalfold in their *WNT7B* transcript fractions. WNT7B can act through FZD8 in cultured cells ^31,32^ and bind FZD1. ^33^ In this tendon, *FZD8* and *WNT7B* peaked together in *COL7A1*-rich fibroblasts, whereas *FZD1* peaked in *LUM* -rich cells. The maps identify cells in which to test WNT responses and MMP14 activity directly. They do not measure signaling, collagen turnover or a response to treatment.

In synovium, macrophages with *MARCO* lay in the surface layer, whereas those with at least two of *LYVE1, MRC1* and *F13A1* lay in the underlying tissue that contains the vessels. In human knees with osteoarthritis, Hamasaki et al. localized MARCO protein mainly to the synovial lining. ^34^ In mouse and human synovium, Hasegawa et al. found LYVE1-positive macrophages around fenestrated capillaries beneath the lining. ^35^ An atlas of the shoulder capsule, by contrast, placed macrophages rich in LYVE1 in the lining. ^18^ In mouse joints, lining macrophages have been reported to form a barrier that restricts inflammation. ^36^ Our maps show where these macrophages lie; we did not test their function.

Stains need the same care as RNA. Both imaging assays showed brighter αSMA and vimentin staining along section edges, more than 1.5-fold within about 40 μm in synovium (**Extended Data Fig. 1g**), although cells there held fewer transcripts, not more. Brightness in this rim may reflect uneven staining as well as the lining itself and should therefore be read with caution. RNA detection in so narrow a rim depends on the assay. In the median piece of tendon rim, 50 by 200 μm, at least five transcripts were expected for 8,119 genes with Atera, 1,199 with Xenium and 695 with Visium HD, among all genes that each assay measures (**Extended Data Fig. 3c**).

This exploratory study of one shoulder cannot establish how often these patterns recur in other patients or distinguish repair after tendon rupture from remodeling associated with recurrent instability. Our intervals describe variation within sections. Each RNA assay used a different tendon section, so the counts cannot establish differences in analytical sensitivity. WNT7B and MMP14 protein levels were not measured, and no genotype data were available for this participant. The original gene list and spatial predictions were retained after clinical review clarified the surgical diagnosis. Only one of two prespecified cell-pair predictions was testable, and the planned comparison did not support it. Of three prespecified criteria, only the one for a shared distribution of *FZD8* and *WNT7B* was met.

Clinical discovery often begins with close observation of a single patient. Mapping five sites in one shoulder extended that practice to the scale of individual cells. In ligament, Atera detected a fibroblast gene signature even where RNA was sparse. In tendon, it resolved differences in *WNT7B* and *MMP14* expression among fibroblasts within the same small regions. By combining whole-transcriptome coverage with cellular resolution, Atera could reveal previously hidden patterns of injury and repair in seemingly quiet fibrous tissues.

## Online Methods

### Participant, tissue and approval

Five tissue specimens were obtained from one male participant during surgery for recurrent shoulder instability. The sampling sites were the synovium, the anterior and posterior bands of the inferior glenohumeral ligament, the middle glenohumeral ligament and the long head of the biceps tendon, which had ruptured. All specimens were frozen after surgery and shipped frozen. An external laboratory fixed them in 10% neutral buffered formalin before paraffin embedding. The study was approved by the ethics committee of The University of Tokyo (2022368NI, “Integrative research on bones and joints”; study period 28 March 2023 to 31 March 2028). The participant gave written informed consent. Further clinical details are omitted to protect the participant’s privacy.

### Sections and assays

The sectioning protocol called for 5-μm sections cut under RNase-free conditions from one paraffin block per site. We mounted sections from all five sites on a single Xenium slide (10x Genomics, PN-3000941). The Xenium guide (CG000578) specifies 3 h at 42 °C followed by overnight drying at room temperature in a desiccator. After deparaffinization and decrosslinking (CG000580), we hybridized the probes overnight at 50 °C, washed the sections, ligated and amplified the probes, stained the sections for cell segmentation and quenched autofluorescence (CG000760). We measured RNA with Xenium Prime on a Xenium Analyzer (10x Genomics; v2 chemistry, instrument software 4.0.1.4, Xenium Onboard Analysis 4.0.1.0), using the Human 5K Pan Tissue and Pathways panel (5,001 genes) and 93 added genes. The stains for cell segmentation were DAPI, antibodies against ATP1A1, CD45 and E-cadherin for the cell boundary, a probe for 18S ribosomal RNA, and antibodies against αSMA and vimentin (0.2125 μm per pixel, planes 3 μm apart).

After the Xenium run, we stored the slide in PBS-T at 4 °C. We treated the sections with 10 mM sodium hydrosulfite to remove the quencher (CG000613), then retrieved antigens in 1× AR9 buffer at 95 °C for 1 h. We incubated the same sections with 33 antibodies for 3 h at room temperature and imaged them on a PhenoCycler-Fusion (Akoya Biosciences, now part of Quanterix, user guide PD-000011, software 2.3.1, 20× objective, 0.51 μm per pixel). Eleven cycles each showed DAPI and three of the antibodies, through reporters carrying ATTO 550, Cy5 or AF750. Two blank cycles had no reporters. The software subtracted autofluorescence and exported 8-bit images. We then stained the sections with hematoxylin and eosin (H&E) and scanned them at 0.27 μm per pixel on a SLIDEVIEW VS200 (Evident, 20× objective). We recorded the added genes and all 33 antibodies, including the 24 conjugated in house. We distinguished laboratory identifiers from supplier catalog numbers. Staining had damaged the tendon on this slide, so tendon histology in the figures comes from the adjacent section measured with Visium HD.

For Atera, we cut separate sections of synovium, anterior inferior ligament and tendon approximately 50 μm from the corresponding Xenium sections and stored them in a desiccator at room temperature. We used the same section preparation as for Xenium and followed the Atera guides for paraffin sections (CG001671) and gene expression (CG001672) without modification. We assayed all three sections on one slide with Atera (10x Genomics; Human Whole Transcriptome Gene Expression panel and chemistry, both v1, instrument software 1.1.4.0, Atera Onboard Analysis 1.1.3.0; 18,049 gene targets, 81 negative control probes and 61 genomic control probes). The Atera run took place 7.6 months after the Xenium run. The segmentation stains, the pixel size and the distance between planes were the same as for Xenium. With both assays the instrument’s software drew the cell outlines from these stains, and from an expanded nucleus where they were lacking (5–12% of the cells in the three tissues measured with both).

For Visium HD, we mounted the tendon section adjacent to the Xenium section on a hydrogel-coated slide (Nexterion Slide H, SCHOTT). We deparaffinized the section, stained it with H&E, scanned it on the SLIDEVIEW VS200 at 0.14 μm per pixel (40× objective), destained it and reversed the crosslinks (CG000684). After probe hybridization and ligation, we transferred the probes to a 6.5-mm Visium HD slide using CytAssist (software 2.3.0.6, 10x Genomics, Human Transcriptome Probe Set v2.1.0, 18,132 genes). We prepared the library according to CG000685 and sequenced it on an AVITI24 (Element Biosciences), obtaining 1.13 billion read pairs (43 and 50 bases, sequencing saturation 97%). Space Ranger 4.1.0 assigned them to the reference GRCh38-2024-A, and we used its 8-μm bins. The Xenium panel shares 4,951 gene symbols with Atera, and 4,876 with both Atera and Visium HD.

We used transcripts with a quality score of 20 or more, the instrument’s assignment of transcripts to cells, and every segmented cell, also those without a transcript, which the instrument’s own medians leave out. Comparisons per area count every transcript at its own position, inside or outside a cell, because about a third of the imaged transcripts of the tendon lie outside cells; for Visium HD we counted all bins under tissue. Control probes were never counted as genes. A cell is positive for a gene when it holds at least one of its transcripts. The *share* of a gene, also called its rate, is its number of transcripts divided by the transcripts of all genes in the same cells or area; graphs give it per 10,000. Only the maps and the comparisons between assays in **Extended Data Fig. 3b,d** and the squares sorted by structure (below) divide by the transcripts of the shared genes instead.

### Tiles, open space and vessel cells

Unless another rule is given, tiles are squares of 200 μm with at least ten cells. A tile of the Xenium section is *readable* when its median cell holds 100 transcripts or more, at least 60% of its cells hold 50 or more, and a genomic control probe is counted, on average, at most 1% as often as a gene. On the Atera section of the ligament a *low-RNA tile* has a median below 100 transcripts per cell and an *RNA-rich tile* 100 or more; a *low-RNA cell* is a cell of a low-RNA tile with fewer than 100 transcripts.

Open space is the glass outside the tissue or in a gap of at least 20,000 μm^2^, mapped on the stain images. The distance of a cell to it is the distance to the *surface* in the synovium and to the *tissue edge* in the tendon. Where the tissue ran out of the image (6.8% of the cells of the anterior inferior ligament on the Xenium section, almost none elsewhere), the border of the image counted as its edge. Smaller gaps and vessel lumens count as tissue, folds that touch are not seen as surface, and a cut edge cannot be told from a natural surface.

We define vessels by protein, because the RNA label “endothelial” depends on the random thinning of the reference in the tendon (**Extended Data Fig. 2**), and because in the synovium one in six cells with this label had almost no CD31 protein (**Extended Data Fig. 5**). In **Figs. 4** and **6** a *vessel cell* has a CD31 or VWF intensity of 20 or more (of 255). In ligament with little RNA (**Fig. 3**) it has CD31 of 20 or more, and cells with VWF alone are in neither group. Cells without a protein value count as other cells. On the Atera sections, which have stains for αSMA and vimentin but no vessel protein, vessel cells hold RNA of at least three of *PECAM1, VWF, CDH5, EMCN* and *CLDN5*.

### Registration and protein per cell

Nuclei of the Xenium and PhenoCycler images were matched as mutual nearest neighbors within 5 μm and aligned by a rigid and an affine transform. We had planned a median distance of at most 2 μm and a partner for at least 65% of the nuclei. The median distance was 0.72 to 1.71 μm at the five sites, but the middle (60.3%) and the posterior inferior ligament (46.5%) missed the second limit. Histology was aligned to the nuclear stain by an affine transform, refined by B-splines at three sites. As matched nuclei had guided this step, we tested it by shifting windows of 120 μm of the histology over the DAPI image: in synovium, middle, anterior inferior and posterior inferior ligament, 98.3%, 56.7%, 87.4% and 75.6% of the windows fitted best within 3 μm of the registered place, against 1.0–1.7% after a shift of 25 μm.

Protein per cell is the mean intensity (0–255) over the nucleus and a ring of 2 μm around it (1 μm in the comparison of all channels with the fibroblast gradient), clipped halfway to the next nucleus. Pixels with a value of 20 or more in at least ten antibody channels were masked as stain artifacts, with a margin of 5 μm. Sixteen of the 33 antibodies were not used for conclusions, most of them because their signal lay near background. S100A4 has no gene on the Xenium panel, so its signal could not be checked against RNA of the same cells; we use it because *S100A4* RNA falls along the same gradient on the Atera and Visium HD sections.

### Check 1: the same part of the tendon in three assays

The tendon sections lay at different angles and covered different lengths. We closed gaps narrower than 100 μm in the tissue outlines and laid those of the Atera and Visium HD sections on the Xenium outline by one rotation and one shift each, without scaling, mirroring or warping (Dice coefficients 0.83 and, inside the capture area of Visium HD, 0.96). We compared the assays in the largest piece present in all three (14.2 mm^2^). The alignment identifies the common area but cannot match individual cells across sections. The Atera section was cut approximately 50 μm from the Xenium section (**Extended Data Fig. 3a**).

For **Fig. 2a** we took the shared gene whose rank by abundance lies nearest the median in all three assays (*PGAP1*). To compare the same gene in the same area (**Fig. 2e** and **Extended Data Fig. 3**) we took only the 1,306 squares of 100 μm that lie wholly inside the shared part (together 13.1 of its 14.2 mm^2^), divided the transcripts of each gene in one assay by those in another (0.5 added to both), and report the median ratio over the shared genes. This ratio depends on the quality limit (Atera to Xenium, 1.8 without a limit and 3.2 with a limit of 30) and on the number of probe sets per gene (medians 5, 3 and 3 for Atera, Xenium and Visium HD), so we also give it for the 418 and 518 genes with equal numbers. Genes per cell are the genes with at least one transcript in a segmented cell; cells without a transcript count, and the interval of the median comes from 1-mm blocks. The sections and the cell outlines differ between the assays, so these medians describe what each assay gives per cell in the shared part of the tendon and not the probes alone. Over the whole sections the medians were 2,193 and 193.

### Check 1: the area that a gene needs

For a gene with share *r* (its transcripts divided by all gene transcripts of the shared part) and a square with *n* gene transcripts, the expected count is *rn*. At each of 30,457 places at least 100 μm inside the shared part, on a grid of 20 μm, we took the side of the smallest square in which the median shared gene has five expected transcripts, and the side for 25 (squares with sides of 20 to 2,000 μm in steps of 20 μm, interpolated between two steps), and report the median over the places. For *WNT7B* on the Atera section we counted the 200-μm squares over the whole tendon in which at least five of its transcripts are expected (377, none blank; of such squares of 100 and 50 μm, 2% of 1,011 and 11% of 1,732 were blank).

We tested the limit of five on tissue that had not been used to set the rates: each section was split into a checkerboard of 1-mm blocks, rates were taken from one half and squares from the other, both ways, for genes with at least 100 transcripts. For this test transcripts were placed at the center of their cell, those outside cells were left out, and squares with sides of 40 to 480 μm were pooled. If a gene were spread evenly, fewer than 1% of the squares with five to six expected transcripts would be blank. In fact 2.3–5.5% were in eight sections, and 28% in the posterior inferior ligament, where only 21 genes could be tested; with 25 to 30 expected transcripts it was 0.1–1.3%, and 4 of 46 squares in the posterior inferior ligament. Genes confined to parts of the tissue are blank more often (*LIF* in tendon, 31% with either count). A blank then shows that the place has less of the gene, not that the tissue lacks it. To find a twofold difference between two places in 80% of cases (exact conditional binomial test, two-sided 5%), the poorer place needs 25 expected transcripts; five suffice in only 18%.

### Genes that tell the tissues apart

The contrast of a gene for a tissue is its lowest rate among the tissues of interest over its highest rate among the others, with 0.05 added to both. The two sets of five genes in **Fig. 2f,g** have the highest contrast among the genes that are not on the Xenium panel. They were chosen in every second 1-mm block and tested in the other blocks. In the blocks used for the choice, a gene needed 100 transcripts over the three sections and detection in 3% of the cells of each tissue of interest; for synovium and ligament it also needed less than 25% of its transcripts in cells labeled endothelial or perivascular, because vessel genes would otherwise fill the set. No pathway and no genetic result entered the choice. The same rule applied to the genes on the panel gave *FGFR2, LIF, IL11, COL7A1* and *ADAM12* for the tendon. With the 1-mm grid laid in 32 ways, *WNT7B* ranked fifth in 10, sixth in 14 and seventh in 8. The two sets of ten genes in the upper rows of **Fig. 2g** were chosen on the Xenium sections alone by the same contrast, without the added constant and without the rule on vessel genes.

### Check 2: genes in cells with few transcripts

Expected counts in **Fig. 3d** give each gene the share of all transcripts that it has in the RNA-rich tiles. Those tiles may hold other kinds of cells, so the expected count is a yardstick and not a null model. Genomic control probes should not depend on expression; they took 56 times (27 to 88) their share in low-RNA cells and mark where background lies on the same axes. To see whether transcripts follow the cells, we divided their density inside the outlines of low-RNA cells by the density 5 to 40 μm away and left out places within 10 μm of a cell with 100 transcripts or more. A gene passed when at least two of its codewords (the barcodes by which the instrument recognizes a transcript) each exceeded the maximum count among the 142 control probes and the 95% interval of the density ratio lay above 1. The codewords carry this test, because control probes are denser inside cells as well. In all, 340 targets passed, against 113 (94 to 133) with codewords dealt at random among the targets, so the list as a whole is informative, but a single member is not proven by the rule alone. Four yardsticks of background differ by more than tenfold, and we report all of them (**Extended Data Fig. 4**): negative control probes, genomic control probes, the density of transcripts around cells, and 544 members of gene families that should be silent here.

For **Fig. 3j** we took the median cell of every tile of the Atera and the Xenium section, counted the genes with a transcript, for all genes and for the 4,951 on both panels, and ranked the tiles. The curves compare tiles of the same rank, not the same places. Background is the mean number of transcripts that a cell of the tile would hold if every target were read at the rate of a genomic control probe: 13.1 on the Atera and 1.9 on the Xenium section. As a number of genes it is an upper limit.

### Check 2: sets of genes

To test whether pooling genes helps (**Fig. 3c** and **Extended Data Fig. 4h**), we chose marker genes in the public cells of nine other adults, not in our sections. For each class with at least 100 cells, we took the share of a gene in each donor with three cells or more of the class, averaged it over the donors, divided this mean by the highest mean of another class (0.05 added to both) and ranked the genes; a gene had to be found in 10% of the class. We left out the 175 targets that are read almost only by one codeword in the low-RNA cells and kept the 50 best genes. Keeping these targets would change one gene of one set. Seen and expected counts of a set are the sums over its genes, calculated as for single genes; background is the mean count of a genomic control probe in the same cells times 50, with an interval from random draws of probes and of 1-mm blocks. We then drew subsets of 1 to 50 genes at random (500 draws) and counted the low-RNA tiles in which the low-RNA cells have five expected transcripts of the subset. In low-RNA cells the fibroblast, macrophage, endothelial and lymphocyte sets held 1,700, 538, 292 and 115 transcripts, against 113 (38 to 206) from background. The most frequent gene, *PRG4*, supplied 29% of the fibroblast set, so no single gene carried it. We suggest four rules for such sets: fix the genes beforehand, compare them with control probes in the same cells, check that neither one gene nor one codeword carries the result, and expect a gain only where the genes are transcribed.

The tendon provided the reference rate for *WNT7B* detection in other tissues (**Fig. 3e**). The expected count of a group of cells is the number of *WNT7B* transcripts it would hold if each cell had the mean count of tendon cells with as many transcripts (classes of half a doubling with at least ten tendon cells, otherwise the nearest class; the 16 cells without any transcript count in the lowest class and add nothing); intervals draw 1-mm blocks of the tendon. We made a statement only where at least five transcripts were expected, and called a count above background only when it exceeded the maximum count among the 81 negative control probes in the same cells. A count sets a limit, not zero: the rate was at most 0.27% of the tendon’s in synovium, 0.55% in the RNA-rich tiles of the ligament and 9.8% in its low-RNA tiles as a whole (upper 95% Poisson limit of the count over the lower limit of the expected number).

### Check 2: collagen, RNA and vessels on the same section

For **Fig. 3f,g**, collagen I is the mean intensity of the pixels within 25 μm of a cell center in each 200-μm tile of the Xenium section with at least 20 cells. For vessel cells (**Fig. 3h,i**), a tile counts as low when it holds at least ten cells without vessel protein and their median is below 20 transcripts; this limit is lower than on the Atera section because Xenium reads fewer genes. We divided the transcripts of each vessel cell by the median of the other cells within 50 μm (at least ten), with one added to both, and took the median of these ratios. Vessel cells linked by steps of 50 μm or less form one group, and intervals draw whole groups: all 46,656 draws for the 6 groups of the middle ligament, 200,000 random draws for the 22 groups of the anterior inferior ligament. The 37 cells with VWF alone held 1.3 times their neighbors’ transcripts; with them, the ratios were 9.1 and 11.2. In the middle ligament 76 of the 90 vessel cells lie in tissue that failed quality control; the 14 others, in two groups, gave a ratio of 4.6.

### Check 3: macrophages, vessels and the tissue layer

Macrophages carry the RNA label macrophage. Two sets that may overlap were read from the transcripts over the nucleus: cells with *MARCO*, and cells with at least two of *LYVE1, MRC1* and *F13A1* (the *LYVE1* set). Lymphocytes were identified by RNA label and, separately, by CD3ε protein in the top 1% of the non-vessel cells of readable tiles. The distance to a vessel is the distance to the nearest vessel cell, center to center. Counted cells lie in readable tiles (on the Xenium section) and are neither vessel cells nor labeled endothelial or mural. On the Atera sections we used the label delivered with the data and whole-cell transcripts.

*Far* cells lie more than 60 μm from a vessel cell and *near* cells at most 30 μm. We compared the share of a set among far and near macrophages in three ways: as counted; inside five bands of distance to the surface (limits 25, 50, 100 and 200 μm); and inside these bands and six classes of tissue layer at once. Differences inside strata were combined with weights *n*_1_*n*_0_/(*n*_1_ + *n*_0_), where *n*_1_ and *n*_0_ are the numbers of far and near macrophages of a stratum; strata with only one of the two do not count. The layer of a cell is the share of lining cells among the other cells within 25 μm (classes: none, and up to 20, 40, 60, 80 and 100%). A lining cell holds two or more of *PRG4, CRTAC1, CD55* and *HBEGF*. Macrophages, cells of vessel walls (vessel cells and cells labeled endothelial or mural) and cells with fewer than 50 transcripts do not enter this share; cells of vessel walls would tie it to the distance from a vessel by construction. All three comparisons use the macrophages with at least three such neighbors: 906 of 1,537 near and 631 of 770 far ones in synovium, 1,029 of 1,130 and 497 of 792 in ligament. Distance alone was a weak control because folds that touch are not seen as surface: a third of the lining cells lay more than 200 μm from open space. **Extended Data Fig. 5** repeats the comparison with 15 rules.

To learn what these comparisons return when the truth is known, we marked the same macrophages at random 1,000 times. The chance of a mark followed the lining alone, measured in another way than in the comparison: by the share of the cells within 40 μm in which *PRG4* makes up at least 1%, or *CRTAC1* at least 0.5%, of the transcripts. In synovium the marks modeled on *MARCO* then differed by 24 and 20 points as counted, by 22 and 19 at equal distance, and by 11 and 7 at equal layer. When the chance followed the very measure of the comparison, 0.7 points were left. With 20 points added to the chance of far cells, 31 and 27 were left at equal layer. Equal layer thus removes about half or more of a false order and keeps a true one that does not act through the layer. What is left can be read only against these values (**Extended Data Fig. 5d** shows those of the other sections).

For lymphocytes the choice of the denominator decides the result. We give their share within 15 μm of a vessel cell over their share in all bands with and without the cells of vessel walls, and their number per area.

### Candidate selection and genetic context across shoulder disorders

The original analysis used frozen shoulder as the search phenotype. Clinical review subsequently established recurrent shoulder instability as the surgical diagnosis. We retained the gene list, pathway selection and planned spatial comparisons. These analyses describe expression in one shoulder and do not test a disease association.

We read the public records of Open Targets ^37^ (credible sets and locus-to-gene scores) and GTEx v10 (expression and significant cis-eQTL of six tissues, none from a joint) ^38^ on 28 November 2026. For frozen shoulder (adhesive capsulitis), we included all signals that reached genome-wide significance (*P* < 5 × 10^−8^) in either FinnGen (release 12) ^22^ or the published meta-analysis. ^21^ We then looked up the lead variants in UK Biobank. ^21^ We located the lead variants relative to genes with GENCODE v42. FinnGen release 12 and UK Biobank share no participants. The meta-analysis and later analyses of UK Biobank ^39,40^ reuse these participants, so we did not count them as further replication. The locus-to-gene score of Open Targets ^41^ ranks the genes at a locus from public data; it does not prove that a gene acts in the disease. **Extended Data Table 1** has one row for each locus (lead variants within 1 Mb) with its strongest signal and up to three genes with at least a tenth of the highest score there. The *LIF* signal was confined to FinnGen. The list of genes was fixed on 28 November 2026, before the Atera data arrived on 23 December 2026. *MMP14* and *LIF* (Xenium, Visium HD) and *WNT7B* (Visium HD) had been examined before, and we singled them out after these data had been seen.

After clinical review we separately queried the saved Open Targets credible sets indexed by the two lead variants shared between UK Biobank and FinnGen, rs28971325 (*WNT7B*) and rs1042704 (*MMP14*). We selected two broader shoulder lesion endpoints, ICD-10 M75 (GCST90474117) and FinnGen R12 (M13_SHOULDER). We recorded the lead of each returned set and its locus-to-gene score. A query can return a set led by another variant. A missing set does not rule out association. Neither endpoint isolates recurrent instability or biceps tendon rupture. We checked each queried variant against significant cis-eQTLs of its corresponding gene in GTEx v10 cultured fibroblasts, skeletal muscle, tibial artery, aorta, non-sun-exposed skin and whole blood. **Extended Data Table 1** summarizes the results. We did not pool endpoints or perform colocalization.

Capsule fibroblasts of nine other adults (four with frozen shoulder) come from a public single-cell data set (E-MTAB-12304) ^18^ of the rotator interval. We used the nine of its ten adult donors whose downloaded sequence files were intact (4,051 cells, 2,815 of them fibroblasts), and left out the fetal samples. Judged by Y-linked genes, the nine donors include both sexes.

### Gradient of gene expression among tendon fibroblasts

Fibroblasts of the Atera tendon section are cells labeled Fibroblast in the supplied `azimuth_coarse` annotation with 500 transcripts or more (*n* = 35,175). Counts were scaled to 10,000 per cell and log-transformed. We took genes detected in 5% of the cells, left out 13 genes, and kept the 2,000 genes whose log values varied most above a quadratic fit of log variance on log mean. They were standardized and clipped at ±8. The first principal component explained 3.2% of their variance. We call the rank of the cells on it the gradient and set its sign so that *LUM* is negative. The lowest and the highest fifth are called *LUM*-rich and *COL7A1*-rich fibroblasts. The score varies without a clear gap, so we do not divide the cells into types. Half of its variance (50.5%) lies between 200-μm tiles. The 13 genes are those named for frozen shoulder by genetic studies or public scores (*WNT7B, MMP14, SFRP4*; ^21^ *TSPAN2* and *NGF*; ^39^ *LIF, AKAP13, MAN2C1, NEIL1* and *SIN3A* ^41^), *EPDR1*, the neighbor of *SFRP4* at a locus of Dupuytren disease, ^42^ *AOC3*, whose plasma protein level is associated with the lead *MMP14* variant in UK Biobank data ^43^ shown by Open Targets, and *ADAMTS1*, which a study of expression data and Mendelian randomization has proposed. ^44^

The weights were used unchanged in every other data set, where each cell received the weighted sum of its own standardized expression over the genes measured there: Xenium fibroblasts (cells with 100 transcripts or more, at least two of nine fibroblast genes and at most one of eight leukocyte and vessel genes; *n* = 51,406, 708 genes), Visium HD squares of 48 μm (500 transcripts or more; *n* = 4,766), and capsule fibroblasts of the nine other adults, standardized within each person. No position and no label was carried from one section to another. For **Extended Data Fig. 3g** we compared, between assays, the change of each gene from the lowest to the highest fifth (ratio of its shares, 0.001 per 10,000 added to both), for genes with at least 300 transcripts in both that had no weight. The interval of this correlation comes from leaving out one 1-mm block of either section at a time (jackknife). Pooling thousands of cells makes this comparison more precise than a map. We also sorted the squares of 100 μm of each section by local structure, that is, into seven equal classes of distance to the tissue edge and, inside each, seven equal classes of their smoothed gradient score (49 groups, as many as the squares of 500 μm). Single genes agreed no better between these groups than between squares of 500 μm at equal coordinates (median *ρ* 0.18, 0.12 and 0.14, against 0.31, 0.20 and 0.23, for Atera with Xenium, Atera with Visium HD, and Xenium with Visium HD; the same 1,157 squares, 1,738 genes). A gene that has a weight (such as *S100A4, POSTN* or *COL7A1*) was placed by a score calculated without it. We compared the rate of a gene in the highest and the lowest fifth of the cells, with intervals from 1-mm blocks (500 μm in synovium and ligament), and counted how many genes of like abundance (half to twice as many transcripts) rose as much. Where cells were compared inside strata we used the Mantel–Haenszel ratio; for its interval the blocks were drawn first and the strata weighted anew in every draw.

Sensitivity analyses assessed the influence of gene selection, transcript counts and tissue location on the gradient (**Extended Data Fig. 6**). We learned the gradient in every second 1-mm block and measured the genes in the others, and learned it again with other numbers of genes and cells, with cells thinned to 1,000 transcripts, with cells far from the edge only, without genes of immediate-early response, hypoxia and heat shock, and from the Xenium or the Visium HD section alone, taking each time, of the three leading components, the one that agreed best with the gradient shown. We also left out cells that hold a transcript of 16 leukocyte genes, or have a macrophage within 50 μm. Over all these versions *WNT7B* rose 3.1- to 8.9-fold and *MMP14* 1.9- to 6.0-fold between the outer fifths. We also compared cells inside five bands of distance to the tissue edge (limits 50, 100, 200 and 400 μm), and the upper with the lower half of the cells in the same 200-μm tile and distance band (groups of at least ten cells), which is what we mean by *the same place*.

RNA of genes known from cartilage (*ACAN, COL2A1, SOX9, CHAD, HAPLN1, CILP2*) or of *COMP*, which tendon uses as well, was found in 57% of the fibroblasts. The rise does not come from these cells: without them it was steeper between the fifths of all cells (*WNT7B* 26-fold, *MMP14* 6.4-fold). But they are most frequent among *LUM* -rich fibroblasts: 98% of the lowest fifth held such RNA or lay within 100 μm of the edge (24% of the highest). In fifths cut anew among the other cells, which span a shorter gradient, the rise was 6.8- and 2.6-fold, and between the halves at the same place 1.6-fold (1.5 to 1.8) and 1.1-fold (1.05 to 1.13). Averaged over tenths of the gradient, cells without and with such RNA held the same share of *WNT7B* (ratio 1.06, 0.96 to 1.16), but in the two lowest tenths those without it held only 0.35 and 0.22 times as much. For the other adults, chance was the ratio reached on 1,000 gradients whose weights had been dealt out at random among the genes (*shuffled*), or dealt out after their mean had been subtracted (*centered*). All nine persons had a higher *MMP14* rate in the highest than in the lowest fifth. As 484 of the shuffled and 54 of the centered gradients also reach nine of nine, we rest the comparison on the size of the rise, which none of them reached.

For protein, we correlated the gradient with each of the 33 antibodies and DAPI in the same cells of the Xenium section (51,295 cells; the other 111 have no nuclear outline). Inside each of the five bands of distance to the edge the correlation was −0.46 to −0.60 for S100A4 and 0.32 to 0.46 for collagen I; at the same place it was −0.22 and 0.20.

### Variation between tiles

For every gene we divided its transcripts in the cells (or bins) of a 200-μm tile of the tendon by all gene transcripts in these cells (tiles with 200 transcripts or more; a cell belongs to the tile of its center) and correlated these shares by Spearman’s coefficient (**Extended Data Fig. 7**). To hold the mix of cells constant, we ranked the part of a tile’s RNA in each of the expression clusters delivered with the data and the shares of two genes, removed the linear dependence on the ranked parts from both genes and correlated the rest. Between cells, we compared fibroblasts with and without *WNT7B* inside the same tile and the same fifth of transcripts per cell.

### Check 4: ligands and receptors within reach

We chose pathways whose ligands had a locus-to-gene score of 0.5 or more in the original frozen shoulder analysis. This gave WNT (*WNT7B*) and the gp130 cytokines (*LIF*). Ligand–receptor pairs came from the consensus resource of LIANA ^45^ (version 1.6.1); of its WNT pairs we used those with a frizzled gene or *ADGRA2*. A receiving cell had to hold every part of the receptor: the frizzled gene and *LRP5* or *LRP6, ADGRA2* and *RECK* for *WNT7A* and *WNT7B*, ^46^ or all genes of a gp130 receptor.

Cells kept the label delivered with the Atera data only if they held at least two marker genes of that label and 100 transcripts or more. A ligand needed 50 transcripts in the section, and a link ten cells with the ligand and ten with the receptor. A receiving cell counts as linked when another cell with the ligand lies within 30 μm of it (center to center). We give linked cells per 1,000 cells of the receiving group. This number grows with the abundance of both genes, with cell density and with the amount of RNA; it measures proximity, not binding or response. We repeated the counts for the largest links with radii of 15 to 60 μm and after thinning the cells to 2,000 and 1,000 transcripts.

For the expected number of linked cells the ligand cells stay where they are and the receptor is exchanged among the receiving cells of the same group, 200-μm tile and fifth of transcripts; it has a closed form. The ratio of observed to expected links is pulled toward 1 where most receiving cells have a ligand cell nearby anyway (**Extended Data Fig. 8d**). To check the receiving side with protein, we compared receptor RNA between vessel cells and other cells of the Xenium section inside the same tile and fifth of transcripts (readable tiles, cells with 100 transcripts or more).

### Check 4: the place of a link

After the initial link counts and before testing whether *FZD8* and *WNT7B* followed the same gradient, we specified the rule, gene lists and interpretation of each outcome. *FZD8* had to rise at least 1.5-fold from the lowest to the highest fifth of the gradient and to be among the steepest 5% of the genes of like abundance, on the Atera and on the Visium HD section, and to rise at the same place on the Atera section. That *WNT7B* and *FZD8* go together over the tiles of the Atera section (*ρ* = 0.57) had been seen before; the Visium HD section had not been looked at for *FZD8*. For this test the gradient was learned again without every gene named in it; the ranks of the cells hardly changed (*ρ* > 0.997), and values for *FZD8* can differ slightly from those along the gradient of **Fig. 5** (1.61 against 1.63 at the same place). A link is called more frequent in *COL7A1*-rich or *LUM* -rich fibroblasts when it is at least 1.5 times as frequent among the receiving cells of that outer fifth as among those of the other, with an interval that excludes 1.

The same plan named 12 sets of response genes and two control sets (handling, low oxygen). A set was judged when three of its genes had 200 transcripts or more. A response special to WNT needed the set that we had not looked at before (*ZNRF3, RNF43, SP5, APCDD1, TNFRSF19*) to rise in both assays and more than every other set. It did not rise (0.9-fold, 0.8 to 1.1, with Atera; 1.1-fold, 0.9 to 1.3, with Visium HD), whereas the set that we had looked at before (*AXIN2, NKD1, NOTUM* ) rose 13-fold with Atera (11 to 16). We therefore make no statement about a response.

### Check 4: neighbors

We took each receiving cell and the cells of the sending group within 30 μm of it, and compared the share of ligand cells among them between receiving cells with and without the receptor; then the same from the side of the ligand cells. The cell groups were those of the links, but *NOTCH3*, one of the receptors tested here, did not count as a marker of mural cells. This share does not depend on how many cells of the sending group lie nearby. Where both groups are fibroblasts, a cell was compared only with cells that agreed in holding the other gene. Like cells came from the same 200-μm tile and class of RNA amount (100 to 200 transcripts, 200 to 400, and so on) and, in the tendon, from the same fifth of the gradient; cells with fewer than 500 transcripts, which have no place on it, formed a class of their own (Mantel–Haenszel ratio, 2,000 draws of blocks). By the plan a pair counted as neighbors by more than place when the ratio was at least 1.10 from both sides and both intervals lay above 1.05. One of two pairs of proteins that act by contact had to meet this bar on both the Atera and the Xenium section: CD55 with ADGRE5, ^24^ or the NOTCH ligands JAG1 and DLL4 with NOTCH3. ^25^ Neither did (**Extended Data Fig. 8i**). By our own rule the measure is therefore not calibrated on known pairs. We do not use it to call a pair, and the plan also ruled out statements about the absence of such pairs. To assess detection, we randomly reassigned ligand positivity within matched groups, keeping the number of positive cells in each group fixed. We weighted the assignments by proximity to receptor-positive cells to simulate an excess. We counted how often the criterion was met in 100 trials per effect size and in 200 trials with no excess. For *WNT7B* with *FZD8* (1.03 from both sides) a simulated excess of a fifth was found every time and one of a tenth in 55%. With no simulated excess, the mean ratio was 1.016. We used this empirical reference because the randomization preserves local counts and the neighborhood graph and does not constrain the mean ratio to unity. At most 1.5% of trials for any pair met the criterion under the null. *JAG1* alone, which the plan listed for information, met the bar on the Atera section (1.13 and 1.18). None of the remaining pairs in the plan met the criterion.

After these ratios had been seen, we read the same pairs again with less held equal (nothing; tile and RNA amount) and, in the synovium, with the layer held equal as well (six classes of the share of lining cells, as in check 3, but told by *PRG4* alone, at least 1% of the transcripts of a cell, because *CD55* is one of the four genes used there). At equal layer a simulated excess of a fifth was found in every trial for *CD55* with *ADGRE5* in both assays and for *JAG1* with *NOTCH3* with Atera, but in only 45% with Xenium. Mural cells hold most of the *NOTCH3* transcripts and wrap the same vessels, so RNA assigned to a neighboring fibroblast by mistake could give the same excess. Counted over the nucleus alone with Xenium, *JAG1* had no excess (0.97, 0.74 to 1.22), but this reading found a simulated excess of one fifth in only 19% of the trials.

### Brightness and RNA at the edge of the sections

We measured the fluorescent stains and the transcripts by their distance to open space, cut edges included (**Extended Data Fig. 1g**). From the brightness of a stain we subtracted the median of open space at least 100 μm away, and divided it by its value 100 to 200 μm inside. In synovium the stain for αSMA and vimentin was more than 1.5 times as bright as inside up to about 40 μm from the edge with both imaging assays, in the ligament up to 45 μm (Atera) and 100 μm (Xenium), in the tendon up to 20 and 35 μm. For the genes that can be read at the edge (**Extended Data Fig. 3c**) we cut the outermost 50 μm along open space, found on each section’s own image within 100 μm of the shared part of the tendon, into pieces 200 μm long, and counted the genes with five or more expected transcripts in the median piece.

### Reference cells and cell names on the Xenium section

Cell names on the Xenium section come from the 4,051 reference cells of nine adult donors, ^18^ integrated with scVI, ^47^ clustered and named by marker genes. Spatial cells hold far fewer transcripts than reference cells, so we thinned the reference to the depth of the spatial data of four sites pooled. Counts were scaled to 10,000 per cell, log-transformed and standardized over 4,583 shared genes, without immediate-early, hypoxia, heat-shock, mitochondrial and ribosomal genes, and projected onto 50 principal components of the reference. Each cell received a probability for each of 14 states from its cosine similarity to donor-balanced centroids (softmax temperature 0.10, set by leaving out one donor at a time). The figures use the class (for example macrophage) with the highest summed probability over its states; only the prespecified test uses the single state.

We compared RNA scores with protein on the same cells by the area under the receiver operating characteristic curve (AUROC), with *high* protein defined as the top 5% of a site (top 1% for CD3ε). The classifier was chosen among ten on these data, so the agreement is no independent validation. T cells and natural killer cells form one class in the reference, and the Xenium panel lacks *NKG7* and *GNLY* ; we call this class lymphocytes. Protein supports macrophage names less well: in readable tiles of the synovium a third of the cells high in CD68 (278 of 832) were named fibroblast, mostly in the lining. The share named macrophage was the same near and far from vessels (64 and 65%), so this loss does not explain the order in **Fig. 4. Extended Data Fig. 2** repeats the thinning with 19 other random draws and the naming without each donor in turn.

### Prespecified test

Before any pair of the states concerned was counted, we fixed a test of two pairs of macrophage and fibroblast states, which a study of the frozen-shoulder capsule had proposed to exchange signals; ^18^ that they lie close together was our prediction. The plan was locked within our group in November 2026 and not registered in public. By then we had seen *POSTN* RNA and protein by site, maps and contacts of broad cell classes, and genome-wide Visium HD tables that include the genes of the hypotheses but no positions. None of these related the two states of a pair to each other. States were named from the whole expression profile, matched for depth. A state was tested only if the classifier, without depth matching, found it in left-out donors with a balanced accuracy of at least 0.60, and a test below 0.70 counted as exploratory. The *POSTN* state (0.512) was therefore not tested, and the *DKK3* state (0.629) and the macrophage state with *MERTK, LYVE1* and *MRC1* (0.689) made the other test exploratory. As planned, we read the *POSTN* pair only from gene scores in neighboring 16-μm bins, without cell names; the planned contrast had no consistent sign (−0.042, −0.088 to 0.007, in synovium and 0.073, 0.047 to 0.105, in tendon). We predicted that this macrophage state is paired with *DKK3* fibroblasts more often than with other fibroblasts, that is, a log odds ratio above 0 among pairs of a fibroblast and a myeloid cell whose nuclear centers lie within 30 μm in readable tiles (0.5 added to each count). We counted 24,024 pairs in synovium and 53,036 in tendon. Each cell could contribute to several pairs. The planned synovial comparison did not support this prediction in the index shoulder. At this distance, the log odds ratio was −0.371 (−0.627 to −0.095, *P* = 0.025) in synovium, which came first in the plan, and 0.402 (0.048 to 0.875, *P* = 0.080) in tendon. The ligaments had too few cells. Intervals come from 2,000 draws of 200-μm blocks. We shuffled labels 1,000 times within strata of tissue piece, cell density and transcripts per cell. The two-sided *P* value was (*k* + 1)/1,001, where *k* is the number of permutations in which the absolute log odds ratio equaled or exceeded the observed absolute value. The shuffles did not use histology zones, although the plan had included them, and their values did not center on zero (means −0.11 in synovium and 0.22 in tendon). The sign in synovium depended on the way of counting: with each fibroblast counted once and nuclear transcripts, the estimate was positive (0.507, 0.224 to 0.796).

### Choice of fields, and images

Every enlarged field was chosen by a rule from tables before its image was opened. The legends state the rules; the square in **Fig. 2d** is the one nearest the median number of transcripts in all three assays. The enlarged fields of **Fig. 4** are the squares with the largest product of the numbers of cells of the groups shown; they are the densest places, not typical ones. The window in **Fig. 5f** is the one, of 36 that lie at least 50 μm inside the edge and hold at least ten cells of the lowest and ten of the highest fifth, whose *WNT7B* and *MMP14* ratios lie closest to those of the section; the field in **Fig. 5d,e** also lies at least 50 μm inside. That in **Fig. 6f** was chosen in the same way for four genes. In four figures the rule was changed after a field had been seen (**Supplementary Note 2**).

Stain images are shown in false colors with a gamma of 0.6 (Atera, Xenium) or 0.8 (PhenoCycler) and one display range per stain and assay, unless the legend gives other values; the gamma was 1.0 for collagen I in **Fig. 5e**, and 0.7 for S100A4 and 0.75 for collagen I in **Extended Data Fig. 6a**. In maps of whole sections each transcript or cell is drawn as a point larger than its true size.

### Statistics, error rates and recalculation

We give medians with quartiles. Intervals (95%) come from bootstrap samples of spatial blocks (1,000 to 5,000 draws; 1-mm blocks unless the legend gives another size). Correlations are Spearman’s. *P* values are given only for the prespecified test. All analyses are exploratory, and we made no correction for multiple comparisons. The results of the Xenium section were known before the Atera data arrived. **Supplementary Note 2** lists the rules that were changed after results had been seen.

The four checks are one short program without other parts of our code. **Supplementary Note 1** lists how often each reading leads to a wrong statement, without and with its check, on held-out squares (check 1), on tendon cells thinned to the RNA of poorer cells (check 2), and on marks or receptors placed at random with a known truth (checks 3 and 4). For example, tendon cells thinned to the RNA of low-RNA cells made 21% of the genes that they transcribe look silent, and 7.4% with the check.

We recalculated the main measurements with separate programs written from analysis definitions without access to the original programs or tables. The project notes contained some provisional values, so this check was not fully blind. For this shoulder, the two calculations differed by at most 0.6 percentage points for the layer analyses and simulated marks. With the same grid origin, finite point estimates of fold changes along the gradient and neighbor ratios differed by at most 3% relative to the original estimates. Differences were larger for some genes with few transcripts, for Visium HD squares with a different grid origin and for the error rates of check 2, which depend on random draws.

### Software and use of AI

Python 3.10.17 and R 4.5.2 were used; figures were drawn with ggplot2. The code draws every panel from the raw instrument files, from cell states that other programs of the same repository produce, and, for the genes at the loci, from saved public records and values of the published study. Claude (Fable 5.2 and Opus 5.6, Anthropic) drafted plans for the analyses, wrote code for the analyses and figures, recalculated results from written definitions in separate sessions, searched the literature and drafted text. OpenAI Codex (gpt-6.3-astra) reviewed plans, code and text, wrote part of the first Atera comparisons and drafted the introduction, results and discussion from lists of claims. It also assisted with revisions and reproducibility checks. Gemini (Google) reviewed earlier drafts and ran earlier analyses of the Xenium section. Google Antigravity assisted with an additional audit of the manuscript, figures, code and numerical results. No image was made by a generative model. All pictures are drawn by code from measured data, apart from the joint outlines in **Fig. 1a** and the graphical abstract and the schematics in **Fig. 6**, which code draws from coordinates. The authors are responsible for verifying the code, results, figures and text and take full responsibility for the work.

## Data availability

This preprint presents summary results in the figures, Extended Data and Supplementary Notes. Public data came from ArrayExpress (E-MTAB-12304), Open Targets and GTEx v10. The spatial RNA, protein and histology data come from one participant. Upon journal publication, these data, including cell and transcript coordinates, will be available under controlled access from the NBDC Human Database.

## Code availability

The analysis and figure code (release R24b) includes a tutorial that runs on simulated data. The code will be released under the MIT license upon journal publication.

## Acknowledgements

We thank the surgical and pathology staff of The University of Tokyo Hospital and the Platform for Advanced Genome Science. This work was supported by the Data Creation and Utilization-type Material R&D Project (DxMT, DxPoly), grant JPMXP1122714694 (H.O.); JST ERATO grant JPMJER2401 (H.O.); JSPS KAKENHI grants JP20K22973, JP21K16703, JP22H05084, JP22KK0272, JP23K15736, JP25H01212, JP25K03459, JP25K12430, JP25K13143, JP25K22681 and JP26H02546 (H.O.) and JP25K22669 (H.O., S.T. and F.Y.); JSPS KAKENHI grants JP16H06279 and JP22H04925 (Platform for Advanced Genome Science, PAGS) (Y.S.); the Takeda Science Foundation (2022, 2024) (H.O.); the Mochida Memorial Foundation for Medical and Pharmaceutical Research (2022) (H.O.); the Astellas Foundation for Research on Metabolic Disorders (2023) (H.O.); the UBE Foundation Research Grant (2026) (H.O.); the Shimadzu Science Foundation (2026) (H.O.); and the Terumo Life Science Foundation (2026) (H.O.).

## Author contributions

Conceptualization: H.O., F.Y. and Y.S. Methodology: H.O., A.K., K.A. and Y.S. Software: H.O. and T.T. Validation: H.O., A.T. and F.Y. Formal analysis: H.O. and T.T. Investigation: H.O., A.T., A.K., T.T. and K.A. Resources: Y.K. and S.T. Data curation: H.O. Writing, original draft: H.O. Writing, review and editing: H.O., A.T. and F.Y. Visualization: H.O. Supervision: S.T. and Y.S. Project administration: A.T., F.Y. and Y.S. Funding acquisition: H.O. and Y.S.

---

**Extended Data Figure 1.**
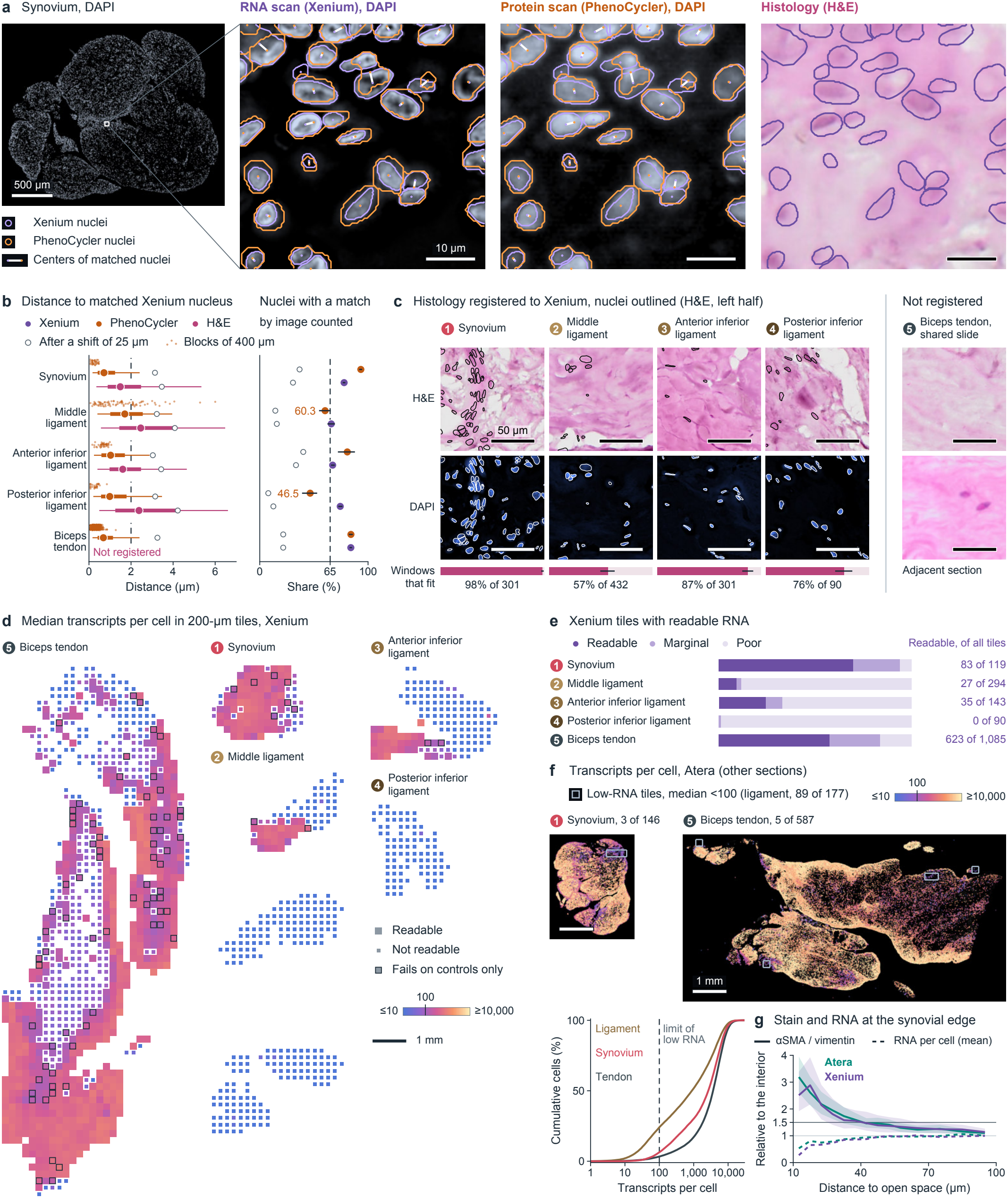
On the shared slide, protein and RNA nuclei match within a median of 0.7–1.7 μm, histology fits within 3 μm in 57–98% of windows at four sites, and RNA is readable in parts of four of five sites. **a**, Square (≥20 nuclei per scan) that matches as well as the whole section. **b**, Medians, quartiles, 5th–95th percentiles of 2,156–60,871 mutual nearest neighbors (protein ≤5 μm; H&E, dark blue spots, ≤8 μm). Dots, block offsets; middle ligament, 26 of 81 exceed 2 μm. Right (2,901–72,387 nuclei) and **c**, 95% intervals (500-μm blocks, 18–255). Dashed, protein criterion (median ≤2 μm, ≥65% in both directions); two ligaments miss it. **c**, Of 218, 224, 189 and 14 squares whose eight neighbors hold ≥5 nuclei, the one with the median number of nuclei that lies nearest the middle of the section. Bars, share of 120-μm windows (≥10 nuclei) in which H&E and log-scaled DAPI fit best ≤3 μm from their registered place (chance, 1–2%; unscaled DAPI, 40–94%). Tendon: the shared section, damaged, and the adjacent section used instead. **d**,**e**, Tiles with ≥10 cells. Readable: median ≥100 transcripts per cell, ≥60% of cells with ≥50, genomic controls ≤1% of the gene rate. Marginal: median ≥25, controls ≤5%. Poor: all others. **f**, 21,532–47,252 cells; 18,049 genes (Xenium, 5,094). **g**, Relative to 100–200 μm inside; 95% intervals, stain only. The darker first 10 μm are omitted. The bright rim may be uneven staining or the lining; its cells hold fewer transcripts. One patient, single sections.

**Extended Data Figure 2.**
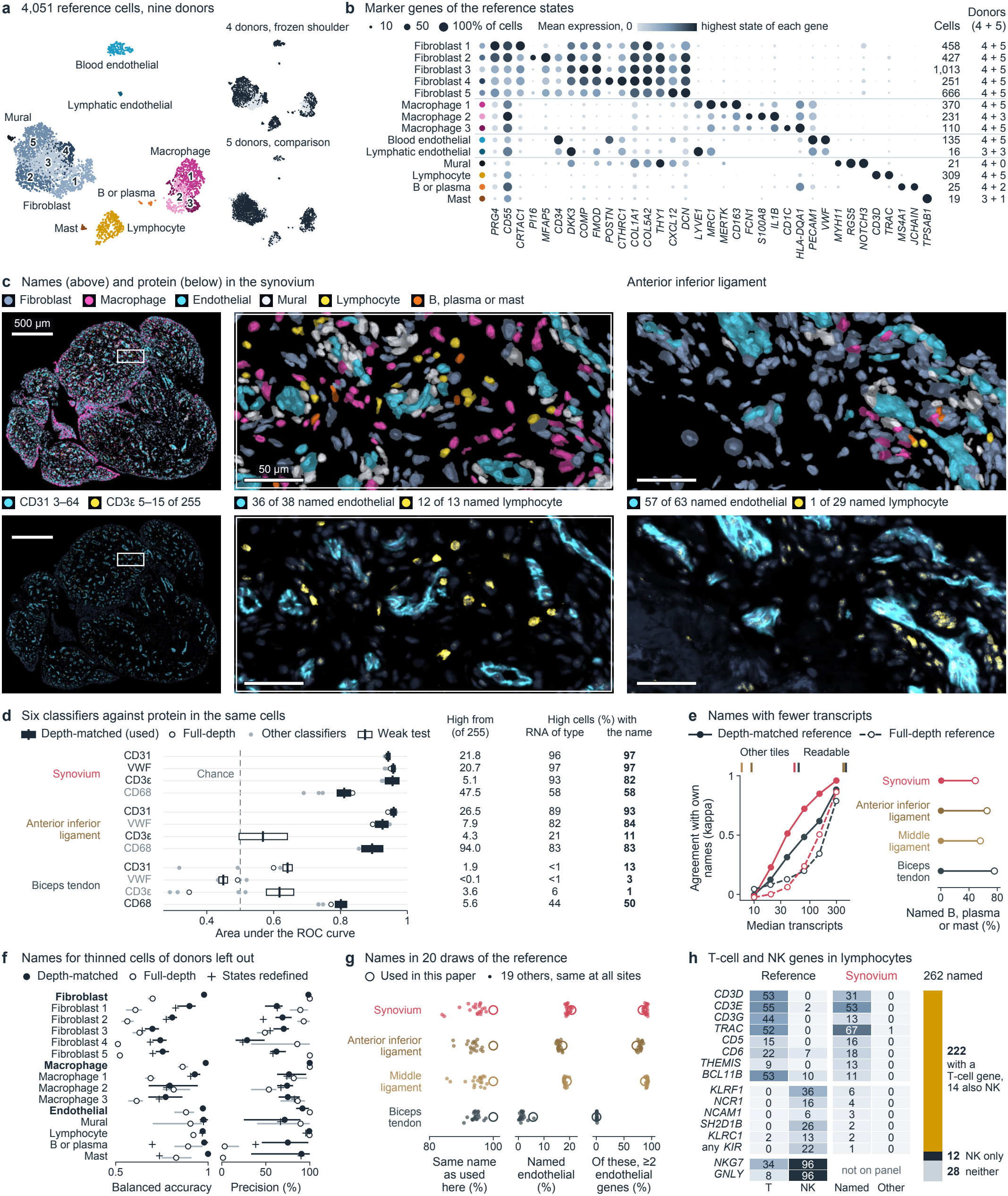
Protein supports endothelial and lymphocyte names in synovium and macrophage names less well; CD3ε in ligament and CD31 in tendon are weak tests. **a**,**b**, Published cells (E-MTAB-12304). **c**, Windows of 320 × 150 μm richest in CD31-high and CD3ε-high cells. The ligament window lies outside the readable tiles (median 27 transcripts per cell; synovium 480). **d**, Endothelial (CD31, VWF), lymphocyte (CD3ε) and macrophage (CD68) scores. High, top 5% per site (CD3ε, 1%). Gray protein name, RNA over the nucleus found the high cells no better than RNA nearby. Weak test, <25% of high cells held RNA of the type. Used: nearest centroid, chosen among ten classifiers on these data. In synovium, 16% of cells named endothelial had CD31 below 5 (of 255), 8% of macrophages CD68 and 39% of lymphocytes CD3ε. **e**, Reference depth-matched to four sites pooled. Left, cells thinned; ticks, medians of tiles. Right, of those named in synovium, 2% (full-depth) or 76% (depth-matched) held a gene of the type. **f**, Bold, pooled classes; single fibroblast states often fail. Redefined, states clustered anew without the donor. **g**, Readable tiles. The draw used here names more cells endothelial than most others. **h**, Cells with ≥1 transcript (%), readable tiles; reference, 278 T and 12 natural killer (NK) cells, told apart by such genes, at equal depth (*KIR3DL1* not measured). Bars, 95% bootstrap intervals over 200-μm blocks (**d**, 17,585–71,894 cells) or nine donors (**f**). One patient, single sections.

**Extended Data Figure 3.**
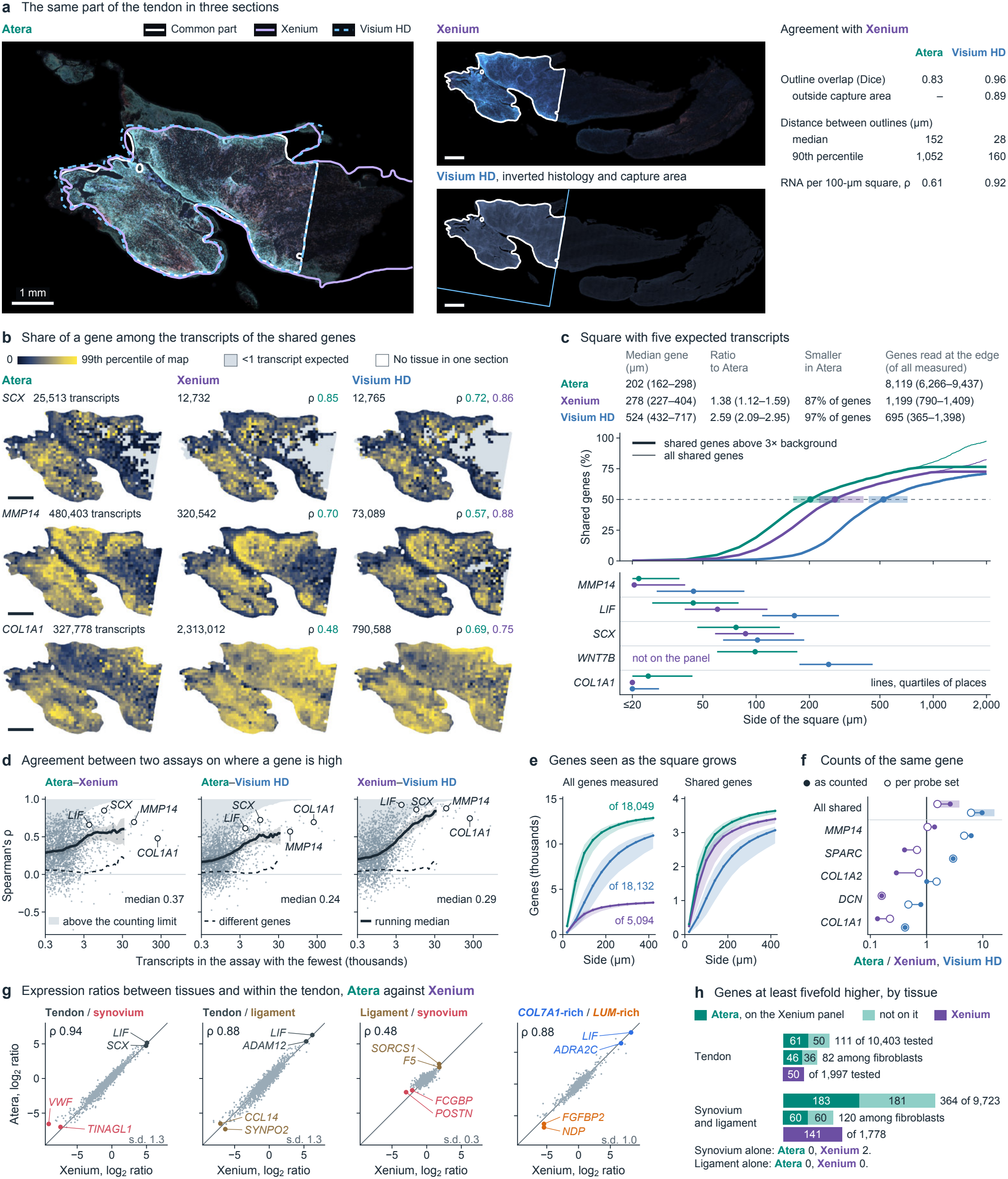
Atera reads a typical gene in the smallest area, and gene changes along the tissue’s own gradient agree between assays. **a**, Sections laid on Xenium’s by outline, without warping. Blue, DAPI; green, 18S; red, αSMA/vimentin; brightness set per assay, tissue outside the common part (14.2 mm^2^) dimmed. Atera and Xenium sections were about 50 μm apart. **b**, Drawn in 100-μm squares; Spearman’s ρ with Atera (green) and Xenium (purple) from the 500-μm squares of **d. c**, 4,876 shared genes; medians of 30,457 places (95% intervals, also in **d**,**e**: 1-mm blocks). Background, control probes (Visium HD, olfactory receptor genes). Edge, all genes of each assay in the median 50 × 200 μm piece of the outermost 50 μm. **d**, Shares in 49 squares of 500 μm; 2,281 genes (≥300 transcripts in every assay). 53 genes with ≥10,000: median ρ 0.79 (Xenium–Visium HD), 0.58 and 0.54 (with Atera). Counting limit, from random halves. **e**, Genes ≥3-fold above background with ≥1 transcript; medians of 1,306 places. **f**, Atera transcripts over those of the other assay, 1,306 squares; after division by the number of probe sets, medians 1.6 (Xenium) and 6.2 (Visium HD); bars, quartiles. **g**, 3,594 genes with ≥20 transcripts in each measurement; 8,063–53,335 cells with ≥100 transcripts in readable tiles; s.d., Atera ratios. Ligament (anterior inferior) and synovium differ little. Right, change along the gradient of Fig. 5 (share in the highest over the lowest fifth of tendon fibroblasts); 2,321 genes (≥300 transcripts in each) that do not define it. Against Visium HD, ρ 0.68 (Atera; 7,194 genes) and 0.72 (Xenium; 1,956). **h**, All cells; *among fibroblasts*, those of these genes that are fivefold there too. Quality ≥20 (Atera, Xenium); **g**,**h**, inside cells. Scale bars, 1 mm. One patient, single sections.

**Extended Data Figure 4.**
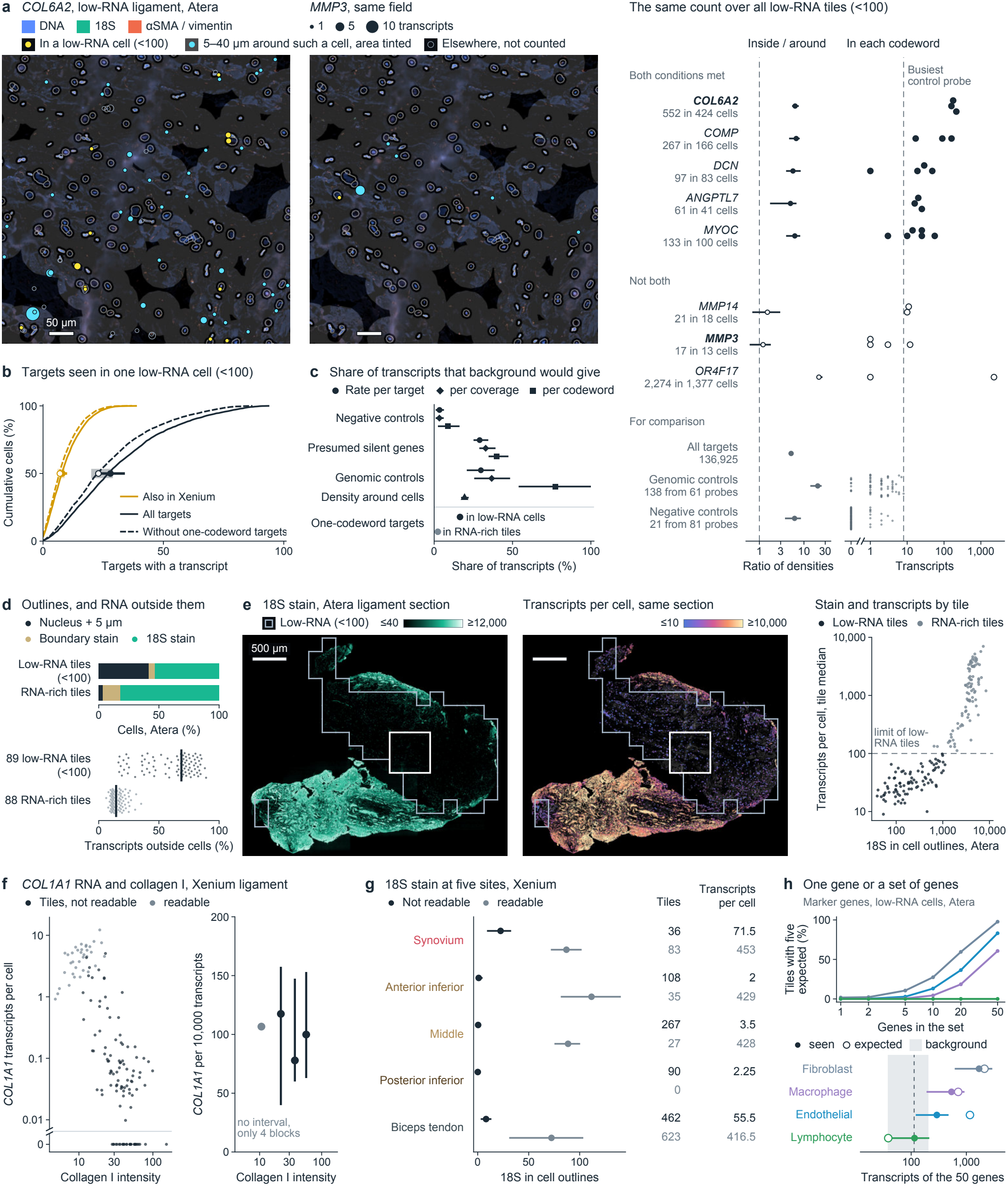
Four aids for reading tissue with little RNA: control probes, codewords, 18S stain and sets of genes. **a**–**e**, Anterior inferior ligament, Atera. Low-RNA tiles, median <100 transcripts per cell; low-RNA cells, <100 in such a tile. **a**, 600-μm square with ≥95% low-RNA cells and average counts. Dots, transcripts joined within 1 μm. Right, density of transcripts inside cells divided by that around them, and transcripts per codeword (barcode) in 3,766 low-RNA cells. For 340 targets, two codewords each exceed all 142 control probes (dashed, highest) and the interval of the density ratio lies above 1 (113 targets with codewords dealt randomly). *MYOC* and *ANGPTL7* were chosen after counting. **b**, Points, medians; dashed, without 175 targets read almost only by one codeword (as *OR4F17*). **c**, Estimates of background by probe set and unit of rate, and from the density around cells; they differ by method. **d**, Outline source, and transcripts outside cells by tile (lines, medians). **e**, 18S stain, also used for outlines; Spearman’s ρ with transcripts 0.92 (0.83–0.94), in low-RNA tiles 0.66 (0.56–0.78). Frame, **a. f**, Another section: *COL1A1* RNA (Xenium) and collagen I protein (PhenoCycler); right, tiles pooled, those not readable in thirds of collagen I. **g**, Medians and quartiles of tiles. Readable, quality rule of Extended Data Fig. 1. **h**, Fifty marker genes per class, chosen in nine other adults. Top, share of the 89 low-RNA tiles with ≥5 expected transcripts, for subsets of the given size (mean of 500 random draws). Bottom, transcripts in low-RNA cells; expected, as in Fig. 3d; background, genomic control probes. Other bars, 95% intervals over 1-mm blocks (**c**, also probes). One patient, single sections.

**Extended Data Figure 5.**
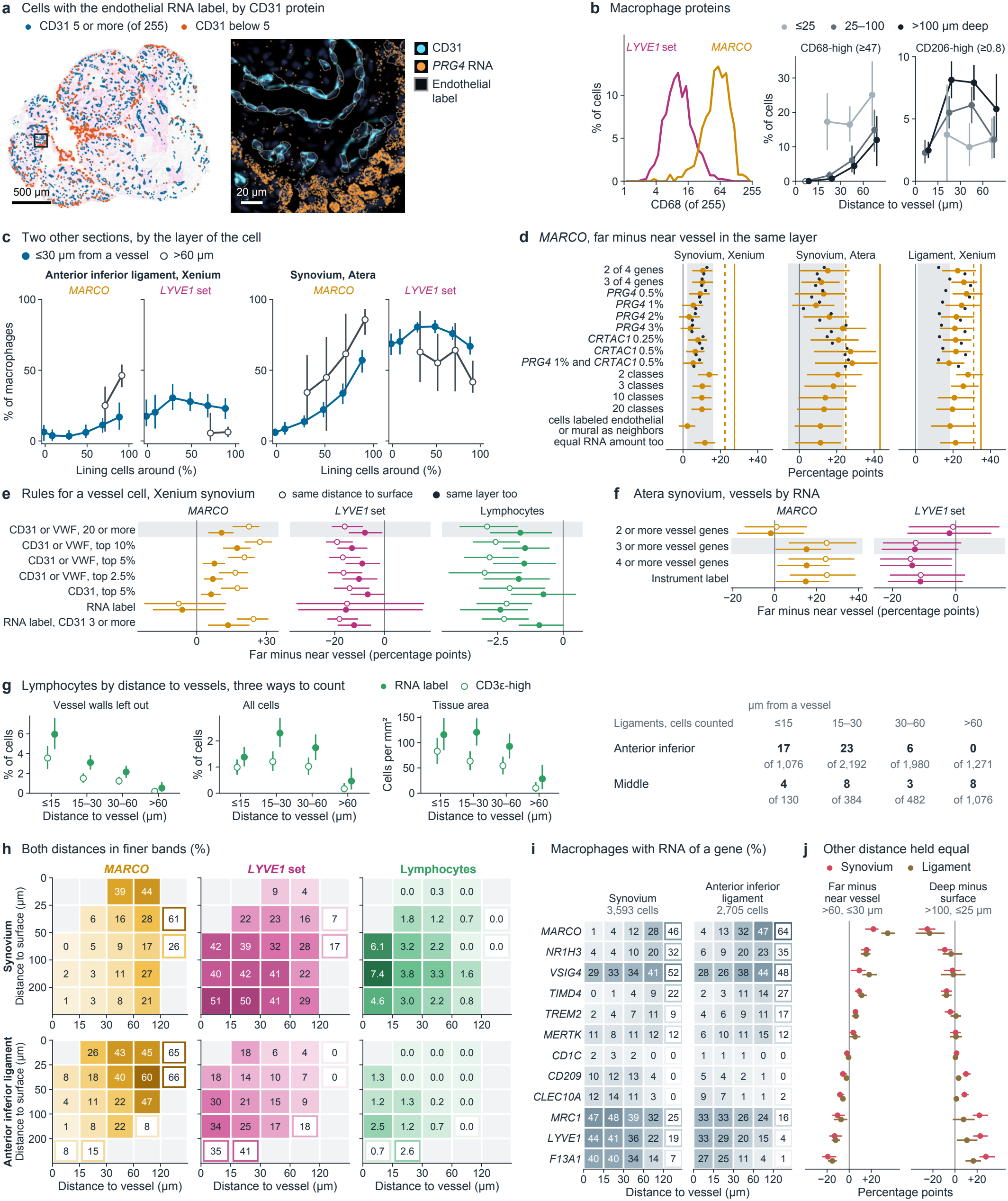
On the Xenium section of the synovium the result of Fig. 4 holds under other rules; on Atera it depends on the rule, and in the ligament more remains than the lining alone leaves. **a**, Of 4,051 cells with this label, 646 have CD31 below 5; 76% of these hold *PRG4* (40% of the others). Right, the square with most cells of both kinds. **b**, Left, macrophages of one set only (*LYVE1*, 1,175; *MARCO*, 390). Right, 19,193 non-vessel cells; high, top 5%; open, zero. **c**, As Fig. 4f; vessel cell on Atera, three or more vessel genes of Fig. 4a. **d**, Rules for a lining cell (genes detected, or percent of transcripts) and other changes; small dots, 15 μm (above) and 40 μm (below) instead of 25. Vertical, as counted (solid), equal distance (dashed). Shaded, marks set by the lining alone, for the rule of Fig. 4 (outer limits of two 95% ranges); a third run, measured as in the comparison, left 0.7, 1.3 and 3.9 points. **e**,**f**, Cells of known layer; shaded, rules of Fig. 4 and of **c**,**d**. With the RNA label alone only 15 macrophages lie far. **g**, Within 15 μm of a vessel over all bands: 2.4 (1.9–3.0) with vessel walls left out, 0.9 (0.7–1.1) among all cells. **h**, Gray, <30 macrophages or <100 cells. **h**,**i**, Framed, <10 blocks. **j**, Left, compared inside bands of distance to the surface; right, inside bands of distance to a vessel. Lines, 95% bootstrap intervals over 200-μm blocks. One patient, single sections.

**Extended Data Figure 6.**
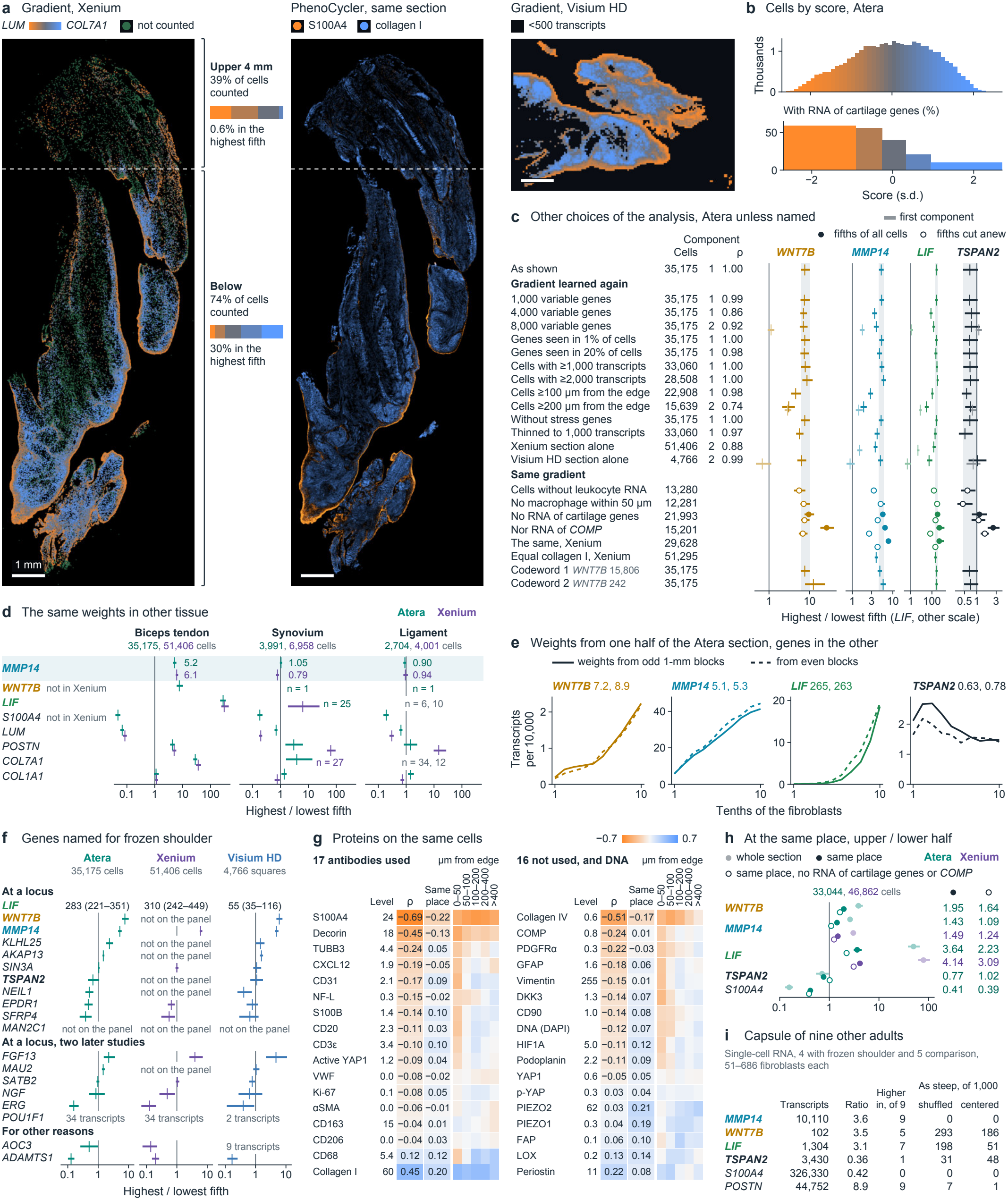
*WNT7B* and *MMP14* rise, by varying amounts, in every analysis that follows the tendon gradient; *MMP14* does not in synovium or ligament. **a**, Rank (Atera weights) of Xenium fibroblasts and 48-μm Visium HD squares. Not counted (Xenium), <100 transcripts or other cells. Bars, fifths of cells ≥100 μm from the edge; line placed after seeing this map. Upper/lower part: *COL2A1* 16 (5–38), *MMP14* 0.09 (0.05–0.13). **b**, Cartilage genes, *ACAN, COL2A1, SOX9, CHAD, HAPLN1, CILP2*. **c**, For each way of learning, the component that agrees best with the gradient (ρ); where this is the second, the first (pale) follows RNA per cell. Filled, fifths of all cells; open, fifths formed anew among the cells left. Shading, top row’s interval. Of 16,048 *WNT7B* transcripts in these fibroblasts, one codeword accounted for 15,806 and the other for 242. **d**, Ligament, anterior inferior. *n*, transcripts, too few for an interval. **e**, Numbers, highest/lowest fifth. **f**, Candidates from published genetic studies and other sources. **g**, Spearman’s ρ, 51,295 cells. Level, 95th percentile of brightness. **h**, Upper against lower half of the cells by score, inside 200-μm tiles and distance bands (Mantel–Haenszel); numbers, same place. **i**, Along none of 1,000 gradients with shuffled weights did *MMP14* rise as steeply, but along 484 it rose in all nine adults (54 when centered, after subtracting the mean weight); *WNT7B* and *LIF* cannot be told from chance. External donors, *MMP14*, frozen shoulder 3.8, comparison 3.6. Edge, open area ≥20,000 μm^2^ (cuts, tears included). Lines, 95% intervals, 1,000 draws of 1-mm blocks (42, 72, 31; elsewhere 0.5 mm, 18–32), gradient fixed. One patient, single sections.

**Extended Data Figure 7.**
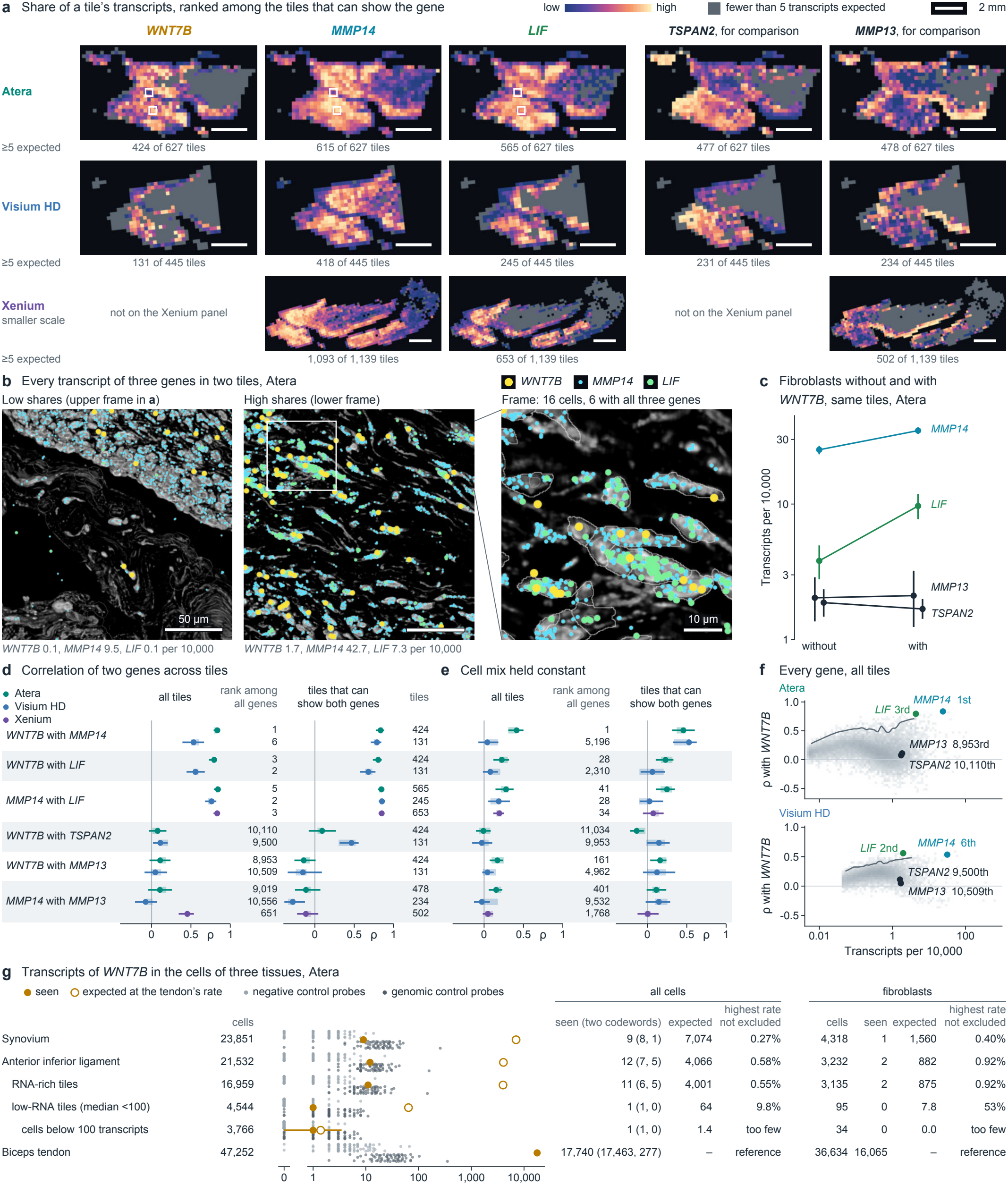
Across 200-μm tiles of the biceps tendon, the shares of *WNT7B, MMP14* and *LIF* rise and fall together, mostly with the cell mix; of three tissues, only the tendon held *WNT7B* above background. **a**, Sections turned to match; frames, two tiles wide. **b**, Tiles nearest the 10th and 90th percentiles of *WNT7B* and *MMP14* shares among 327 (≥50 cells; for the two shown, also in each neighboring tile); window with most cells holding all three. **c**, Fibroblasts (≥500 transcripts), 22,261 without and 8,673 with *WNT7B*, matched by tile and RNA fifth. **d**, Spearman’s ρ; rank of the second gene among 13,697, 11,032 and 3,686 genes; pale bars, 16 grid positions. **e**, Shares of 25, 11 and 14 expression clusters (from the same counts) held constant: ρ falls from 0.79–0.84 to 0.23–0.41 (Atera) and 0.53–0.76 to 0.04–0.19 (Visium HD); clusters account for 89–97% of the covariance of the ranks. In tiles with five expected transcripts of both genes, the correlation of *WNT7B* with *MMP14* stays above 0 in both assays. **f**, Genes with ≥100 transcripts; line, 99th percentile at similar abundance. **g**, As Fig. 3e. One of two codewords (barcodes) reads 98% in tendon, 8 of 9 in synovium, but 7 of 12 in ligament (all tiles), pointing to background. Highest rate not excluded (% of tendon): upper limit seen over lower limit expected; too few, <5 expected. Lines, 95% intervals (1-mm blocks). One patient, single sections.

**Extended Data Figure 8.**
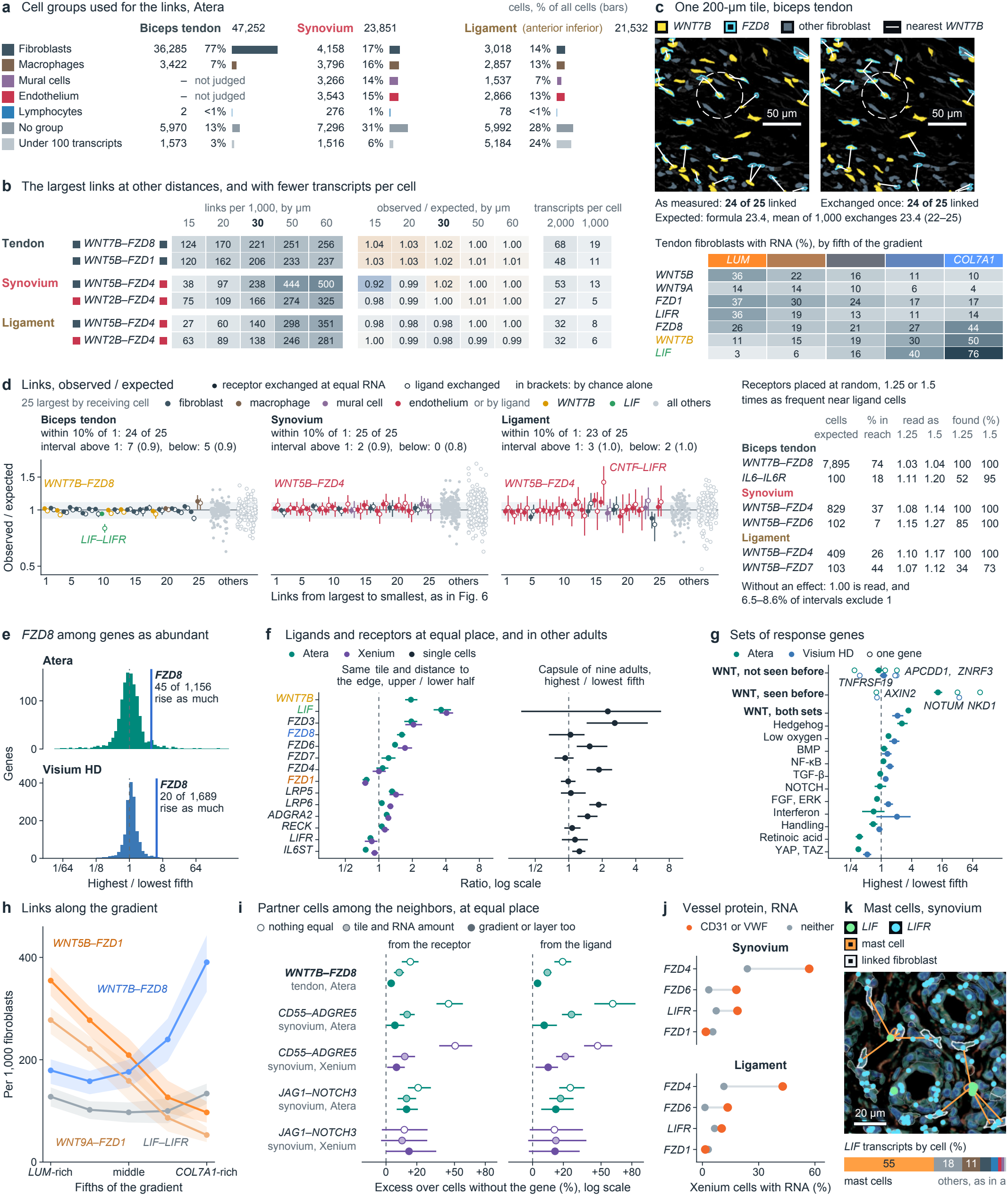
The leading link of the tendon is about as frequent as the abundance and the place of its two genes predict. **a**, Group, cell label with ≥2 marker genes; not judged, labels almost missing. **b**, Bold, distance of Fig. 6. Synovium, third link (leads at 15–20 μm). Right, cells thinned. **c**, 90th-percentile tile of Extended Data Fig. 7b. **d**, Links with ≥20 expected cells; receptor or ligand exchanged within group and tile. Right, receptors placed at random. Where nearly every cell has a ligand cell within 30 μm, the ratio stays near 1; **i** therefore compares shares. **e**, Genes with half to twice the transcripts of *FZD8*. **f**, Selected genes, ≥200 transcripts. **g**, Sets of response genes fixed beforehand; seen before, sets with previously known correlations with *WNT7B*. No point, fewer than three genes with 200 transcripts. **h**, Fifths of the receiving fibroblasts. **i**, Neighbors within 30 μm: share of partner cells, around cells with the gene against cells without. Neither planned contact pair (*CD55*–*ADGRE5*; *JAG1* or *DLL4* with *NOTCH3*) met the bar (Methods). *JAG1* alone, listed for information, met it with Atera. The comparison at equal layer (share of lining cells, *PRG4*) was added afterwards; there a simulated 20% excess was found in every trial, but for *JAG1* with Xenium in 45% of them. **j**, Matched by tile and RNA amount. **k**, Field with most linked fibroblasts; stains, Fig. 1c. 95% intervals, bootstrap over 1-mm (tendon) or 400-μm blocks (22–72); nine adults, over persons. One patient; proximity, not binding.

**Extended Data Table 1.**
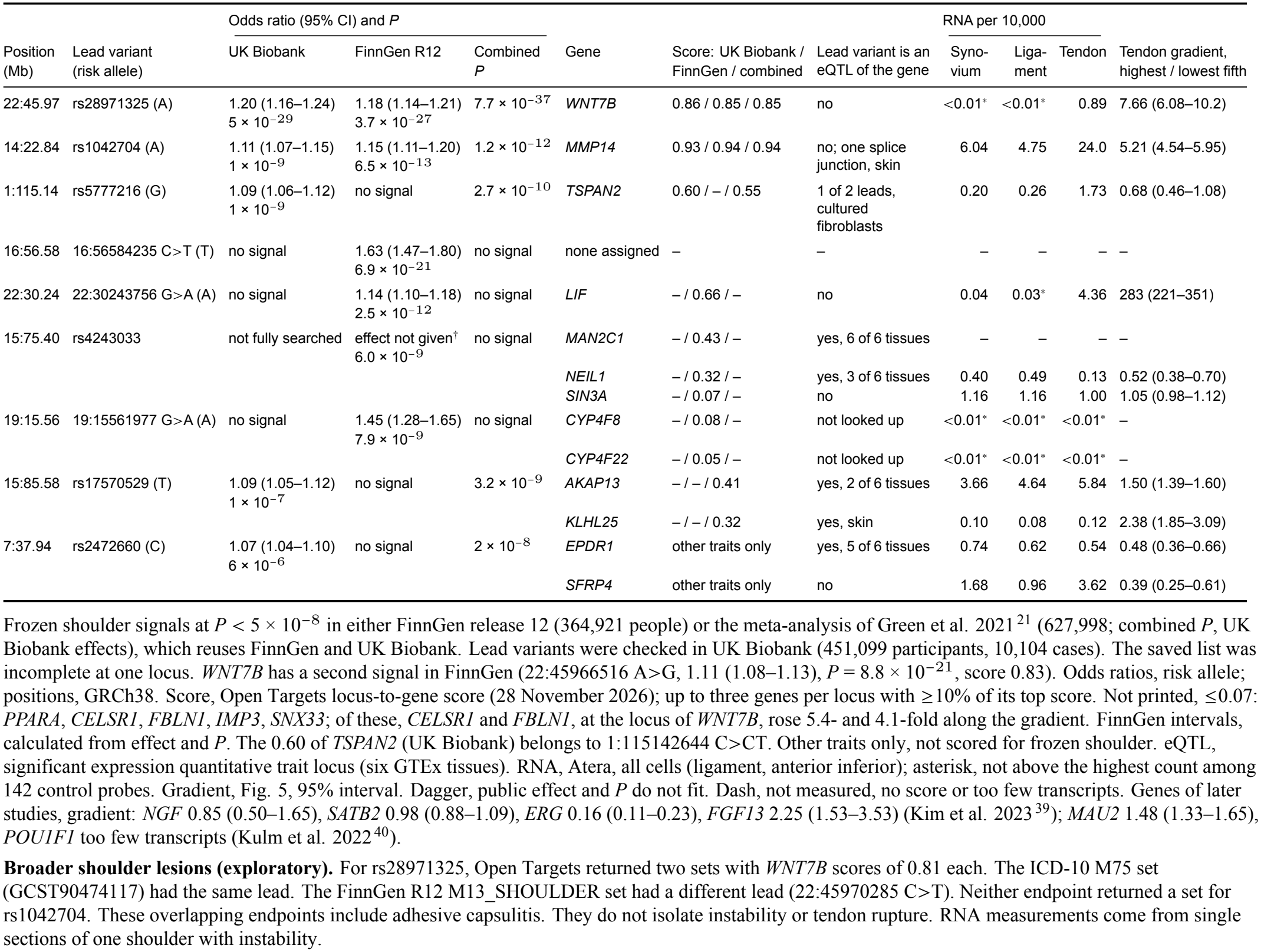
Genetic evidence from shoulder studies and RNA abundance in the index shoulder.

|  |  | Odds ratio (95% CI) and *P* |  |  |  |  |  | RNA per 10,000 |  |  |  |
| Position (Mb) | Lead variant (risk allele) | UK Biobank | FinnGen R12 | Combined *P* | Gene | Score: UK Biobank / FinnGen / combined | Lead variant is an eQTL of the gene | Syno-vium | Liga-ment | Tendon | Tendon gradient, highest / lowest fifth |
|---|---|---|---|---|---|---|---|---|---|---|---|
| 22:45.97 | rs28971325 (A) | 1.20 (1.16–1.24)<br>5 × 10<sup>−29</sup> | 1.18 (1.14–1.21)<br>3.7 × 10<sup>−27</sup> | 7.7 × 10<sup>−37</sup> | *WNT7B* | 0.86 / 0.85 / 0.85 | no | <0.01<sup>*</sup> | <0.01<sup>*</sup> | 0.89 | 7.66 (6.08–10.2) |
| 14:22.84 | rs1042704 (A) | 1.11 (1.07–1.15)<br>1 × 10<sup>−9</sup> | 1.15 (1.11–1.20)<br>6.5 × 10<sup>−13</sup> | 1.2 × 10<sup>−12</sup> | *MMP14* | 0.93 / 0.94 / 0.94 | no; one splice junction, skin | 6.04 | 4.75 | 24.0 | 5.21 (4.54–5.95) |
| 1:115.14 | rs5777216 (G) | 1.09 (1.06–1.12)<br>1 × 10<sup>−9</sup> | no signal | 2.7 × 10<sup>−10</sup> | *TSPAN2* | 0.60 / – / 0.55 | 1 of 2 leads, cultured fibroblasts | 0.20 | 0.26 | 1.73 | 0.68 (0.46–1.08) |
| 16:56.58 | 16:56584235 C>T (T) | no signal | 1.63 (1.47–1.80)<br>6.9 × 10<sup>−21</sup> | no signal | none assigned | – | – | – | – | – | – |
| 22:30.24 | 22:30243756 G>A (A) | no signal | 1.14 (1.10–1.18)<br>2.5 × 10<sup>−12</sup> | no signal | *LIF* | – / 0.66 / – | no | 0.04 | 0.03<sup>*</sup> | 4.36 | 283 (221–351) |
| 15:75.40 | rs4243033 | not fully searched | effect not given<sup>†</sup><br>6.0 × 10<sup>−9</sup> | no signal | *MAN2C1* | – / 0.43 / – | yes, 6 of 6 tissues | – | – | – | – |
|  |  |  |  |  | *NEIL1* | – / 0.32 / – | yes, 3 of 6 tissues | 0.40 | 0.49 | 0.13 | 0.52 (0.38–0.70) |
|  |  |  |  |  | *SIN3A* | – / 0.07 / – | no | 1.16 | 1.16 | 1.00 | 1.05 (0.98–1.12) |
| 19:15.56 | 19:15561977 G>A (A) | no signal | 1.45 (1.28–1.65)<br>7.9 × 10<sup>−9</sup> | no signal | *CYP4F8* | – / 0.08 / – | not looked up | <0.01<sup>*</sup> | <0.01<sup>*</sup> | <0.01<sup>*</sup> | – |
|  |  |  |  |  | *CYP4F22* | – / 0.05 / – | not looked up | <0.01<sup>*</sup> | <0.01<sup>*</sup> | <0.01<sup>*</sup> | – |
| 15:85.58 | rs17570529 (T) | 1.09 (1.05–1.12)<br>1 × 10<sup>−7</sup> | no signal | 3.2 × 10<sup>−9</sup> | *AKAP13* | – / – / 0.41 | yes, 2 of 6 tissues | 3.66 | 4.64 | 5.84 | 1.50 (1.39–1.60) |
|  |  |  |  |  | *KLHL25* | – / – / 0.32 | yes, skin | 0.10 | 0.08 | 0.12 | 2.38 (1.85–3.09) |
| 7:37.94 | rs2472660 (C) | 1.07 (1.04–1.10)<br>6 × 10<sup>−6</sup> | no signal | 2 × 10<sup>−8</sup> | *EPDR1* | other traits only | yes, 5 of 6 tissues | 0.74 | 0.62 | 0.54 | 0.48 (0.36–0.66) |
|  |  |  |  |  | *SFRP4* | other traits only | no | 1.68 | 0.96 | 3.62 | 0.39 (0.25–0.61) |

Frozen shoulder signals at *P* < 5 × 10<sup>−8</sup> in either FinnGen release 12 (364,921 people) or the meta-analysis of Green et al. 2021<sup>21</sup> (627,998; combined *P*, UK Biobank effects), which reuses FinnGen and UK Biobank. Lead variants were checked in UK Biobank (451,099 participants, 10,104 cases). The saved list was incomplete at one locus. *WNT7B* has a second signal in FinnGen (22:45966516 A>G, 1.11 (1.08–1.13), *P* = 8.8 × 10<sup>−21</sup>, score 0.83). Odds ratios, risk allele; positions, GRCh38. Score, Open Targets locus-to-gene score (28 November 2026); up to three genes per locus with ≥10% of its top score. Not printed, ≤0.07: *PPARA*, *CELSR1*, *FBLN1*, *IMP3*, *SNX33*; of these, *CELSR1* and *FBLN1*, at the locus of *WNT7B*, rose 5.4- and 4.1-fold along the gradient. FinnGen intervals, calculated from effect and *P*. The 0.60 of *TSPAN2* (UK Biobank) belongs to 1:115142644 C>CT. Other traits only, not scored for frozen shoulder. eQTL, significant expression quantitative trait locus (six GTEx tissues). RNA, Atera, all cells (ligament, anterior inferior); asterisk, not above the highest count among 142 control probes. Gradient, Fig. 5, 95% interval. Dagger, public effect and *P* do not fit. Dash, not measured, no score or too few transcripts. Genes of later studies, gradient: *NGF* 0.85 (0.50–1.65), *SATB2* 0.98 (0.88–1.09), *ERG* 0.16 (0.11–0.23), *FGF13* 2.25 (1.53–3.53) (Kim et al. 2023<sup>39</sup>); *MAU2* 1.48 (1.33–1.65), *POU1F1* too few transcripts (Kulm et al. 2022<sup>40</sup>).
**Broader shoulder lesions (exploratory).** For rs28971325, Open Targets returned two sets with *WNT7B* scores of 0.81 each. The ICD-10 M75 set (GCST90474117) had the same lead. The FinnGen R12 M13\_SHOULDER set had a different lead (22:45970285 C>T). Neither endpoint returned a set for rs1042704. These overlapping endpoints include adhesive capsulitis. They do not isolate instability or tendon rupture. RNA measurements come from single sections of one shoulder with instability.

## Supplementary Note 1: How often the checks err

We measured how often a reading is wrong without and with its check in cases where the answer is known (`check_errors.py`). **Check 1, area**. The rate of each gene came from one half of a checkerboard of 1-mm blocks, and we counted blank squares of 200 μm in the other half (genes with 100 transcripts or more). **Check 2, expected number**. We thinned tendon cells to the numbers of transcripts of the low-RNA cells, or took tendon cells with as little RNA, and looked for the genes that the other half of the tendon transcribes. **Check 3, layer**. Macrophages were marked at random by the lining alone, or with 20 points added for cells far from vessels. **Check 4, neighbors**. We randomly reassigned ligand positivity among matched cells, with or without a simulated excess.

| Known answer and wrong reading | Without check | With check | Can be judged |
|---|---|---|---|
| *Check 1: a 200-µm square is blank, but the gene is transcribed in the section* |  |  |  |
| Atera: synovium, ligament, tendon | 11, 47, 26% | 0.5, 0.7, 0.7% | 70, 35, 47% |
| Xenium: synovium, tendon | 13, 49% | 0.6, 0.9% | 60, 20% |
| Visium HD: tendon | 42% | 0.5% | 19% |
| A twofold difference between two places is missed (5 or 25 transcripts expected in the poorer place) | 82% | 20% |  |
| *Check 2: a gene looks silent in cells with little RNA, but the tendon transcribes it* |  |  |  |
| Tendon cells thinned to the RNA of low-RNA cells | 21% | 7.4% | 47% |
| Tendon cells that hold as little RNA themselves | 53% | 8.5% | 15% |
| *Check 3: marks set by the lining alone differ between macrophages far from and near vessels (percentage points)* |  |  |  |
| Xenium, synovium | 20–24 | 7.3–11 |  |
| Xenium, ligament | 20–22 | 7.6–11 |  |
| Atera, synovium | 10–38 | 0.2–18 |  |
| Xenium, synovium, with a true difference of 20 points | 40–44 | 27–31 |  |
| *Check 4: cells with the receptor seem to have more ligand cells beside them (share of trials)* |  |  |  |
| No cell seeks another: *WNT7B* at *FZD8*, *CD55* at *ADGRE5* | 100, 100% | 0, 0% |  |
| A true excess of a fifth is missed |  | 0, 0% |  |
| A true excess of a tenth is missed |  | 45, 52% |  |

## Supplementary Note 2: Choices made after seeing results

- *Vessel cells in ligament with little RNA* (Fig. 3h,i). The first rule was CD31 or VWF; we then took CD31 alone. Methods gives the ratios for both.
- *Tissue layer* (Fig. 4). Cells of vessel walls were first counted as neighbors, which ties the layer to the distance from a vessel. The difference in *MARCO* at equal layer was then 2.3 instead of 10.7 points (Extended Data Fig. 5).
- *Bands of distance to the surface* (Fig. 4). The limits of 25 and 100 μm were set after finer bands had been seen.
- *Gene families that should be silent* (Extended Data Fig. 4c). We left out 20 members that RNA-rich cells show. With one of them, *OR4F17*, this estimate of background would be 84% instead of 29%.
- *Enlarged fields*. The rule was changed after a field had been seen for Figs. 2d, 3h and 5f and Extended Data Fig. 4a.

